# A quantitative operant paradigm for assessing sequential spatial memory in rats

**DOI:** 10.64898/2026.12.11.773185

**Authors:** Ravindra Sahu, Krzysztof Maćkiewicz, Dmytro Tkachenko, Witold Żakowski, Kalina Domkowicz, Olga Polniak, Paulina Kaźmierska-Grębowska, Daniel Wiśniewski, Józef Kotus, Johannes Niediek, John P. Aggleton, Shane M. O’Mara, Maciej M. Jankowski

**Affiliations:** BioTechMed Center, Multimedia Systems Department, Faculty of Electronics, Telecommunications and Informatics, Gdansk University of Technology, Gdansk, Poland; Department of Animal and Human Physiology, Faculty of Biology, University of Gdansk, Gdansk, Poland; Department of Biomedical Engineering, Faculty of Electronics, Telecommunications and Informatics, Gdansk University of Technology, Gdansk, Poland; Department of Neurobiology, Faculty of Biology and Environmental Protection, University of Lodz, Lodz, Poland; Multimedia Systems Department, Faculty of Electronics, Telecommunications and Informatics, Gdansk University of Technology, Gdansk, Poland; Machine Learning Group, Technische Universität Berlin, Berlin, Germany; School of Psychology, Cardiff University, Cardiff CF10 3AT, United Kingdom; Trinity College Institute of Neuroscience, Trinity College Dublin, Dublin 2, Ireland

**Keywords:** Sequential spatial memory, Operant conditioning, Automated behavioral testing, Quantitative behavioral analysis, Scopolamine, Rats

## Abstract

In natural environments, animals often obtain rewards by performing a sequence of actions across space rather than by making a single response. Among diverse animal taxa, memory guides repeated movements between distributed resources and goals, which can become organized into learned routes and sequences. In the laboratory, appetitive instrumental conditioning provides a controlled framework for studying how animals learn and remember spatially organized sequences of actions. When implemented in automated environments, it enables the collection of high-resolution data across hundreds of trials, supporting fine-grained behavioral analysis.

Our work introduces an automated operant paradigm for investigating sequential spatial memory through ordered instrumental actions in rats. The paradigm is specifically designed for compatibility with chronic electrophysiological recordings and deep brain stimulation (DBS), while providing automated training and testing of location and sequence specific responses. It is implemented in an open-source, low-cost behavioral environment with adjustable parameters including spatial layout, sequence length, cues, timing, and reward size. It consists of an open-field arena with a single reward-dispensing area and nine equally spaced floor buttons arranged in a 3 × 3 grid, which rats activate by applying only a fraction of their body weight. Task control, reward delivery, and sensory feedback are fully automated using a PC and a microcontroller that manage the floor switches, reward dispenser, speaker, and a 64-LED array signaling reward delivery.

Rats were trained to perform a predefined sequence of spatially distributed instrumental responses. The resulting behavioral dataset enabled quantification of sequential spatial memory using successful trials, error analysis, response timing and video tracking. To validate the task, rats were challenged with a dose-response series of subcutaneous scopolamine to identify the behavioral measures most sensitive to muscarinic receptor blockade, a well-established manipulation known to impair spatial memory. Based on the analysis of response sequences and error types, we developed an analytical framework for quantifying sequential spatial memory.

## Introduction

Memory-guided behavior often requires multiple spatial goals to be organized into sequences, such that the appropriate next goal depends on what has already occurred. Successful behavior therefore requires remembering not only relevant locations, but also which location should be visited or acted upon next (Eichenbaum, 2000; Wikenheiser and Redish, 2015; Buzsáki and Tingley, 2018; El-Gaby et al., 2024).

Related demands are found in natural behavior across species. Animals often revisit known profitable locations, and constraints on travel and resource acquisition can lead to repeated sequences of visits (Riotte-Lambert et al., 2017). A clear example is trapline foraging in bumblebees, which learn the locations of multiple feeding sites and gradually develop stable routes linking them in an efficient sequence (Lihoreau et al., 2012). Food-caching animals also rely on memory for multiple spatially distributed locations (Pravosudov and Smulders, 2010; Mordechay and Forkosh, 2024). Among rodents, grey squirrels remember the locations of their own caches (Jacobs and Liman, 1991), while wild agoutis remember and repeatedly revisit their own cache locations (Hirsch et al., 2013). Similarly, food-caching birds use memories of previous caching events to guide subsequent visits to individual cache sites (Applegate and Aronov, 2022). Experienced wild painted turtles follow precise, learned routes between habitats, and disrupting their spatial memory with scopolamine causes them to deviate from these routes (Roth and Krochmal, 2016). Male poison frogs remember multiple tadpole deposition sites and return to previously discovered pools (Beck et al., 2017), while free-ranging fruit bats use long-term spatial information to navigate towards familiar feeding sites (Tsoar et al., 2011). Even in fish, pikeperch repeatedly return to the same resting site after long nocturnal foraging excursions (Říha et al., 2026), while cleaner wrasse remember what resource they previously encountered and when it was encountered (Salwiczek and Bshary, 2011). Across these diverse behaviors and species, spatial memory guides movements and actions among multiple locations based on previous experience.

Controlled experiments in rodents show that spatial memory can extend beyond individual locations to their order within a sequence. Hippocampal activity can prospectively represent trajectories towards spatial goals (Wikenheiser and Redish, 2015), while mice can learn sequential relationships between multiple spatial goals and generalize this structure across different physical configurations (El-Gaby et al., 2024). These findings are consistent with the broader view that hippocampal memory organizes experiences as sequences of events and places (Eichenbaum, 2000) and with the proposed role of the hippocampus as a sequence-generating system (Buzsáki and Tingley, 2018).

In many behaviors, however, reaching a spatial goal is only one step in an ongoing sequence. At each location, an animal may need to perform an action, observe its consequence, and then use this information to determine what to do and where to go next. Such behavior can therefore follow a recurring structure: select a spatial goal → navigate to it → act at that location → update the current state → select the next goal. This links spatial memory with instrumental action and action–outcome learning, through which animals learn the consequences of their actions and use this information to guide subsequent choices (Balleine and O’Doherty, 2010; Dezfouli and Balleine, 2013).

These behavioral processes require spatial information, ongoing actions, and their outcomes to be integrated over time. At the neural level, hippocampal activity reflects not only current location, but also upcoming goals, trajectories, and the sequential structure of behavior (Wikenheiser and Redish, 2015; Buzsáki and Tingley, 2018; El-Gaby et al., 2024). Recent work further shows that hippocampal population activity can be organized around internally generated action plans, with neuronal sequences predicting upcoming choices and changing as animals progress towards their goals (Zutshi et al., 2025). Together, these findings suggest that spatial memory and ongoing action are closely linked within neural representations of behavioral sequences.

Investigating these processes requires behavioral paradigms that preserve this interaction between spatial memory, sequential organization, and action while allowing each component to be measured. Ideally, such paradigms should allow animals to move freely between multiple spatial goals, perform discrete instrumental responses at these locations, and make alternative or incorrect responses without immediately terminating the ongoing behavior. At the same time, the task should provide precisely defined events that can be aligned with neural activity and experimentally manipulated.

To address these requirements, we developed a quantitative operant paradigm for assessing sequential spatial memory in freely moving rats, which we refer to as the Switchboard Test. Animals navigate between nine evenly distributed response locations equipped with arcade buttons that can be pressed with a fraction of their body weight. They gradually learn to perform a defined sequence of these instrumental responses to obtain a reward, with distinct sounds signaling correct and incorrect responses as well as reward delivery. The paradigm allows continuous, self-initiated behavior in which animals freely choose their movements and actions, without externally imposed trial timing, time-outs, or punishment for unsuccessful attempts.

Throughout the task, distinct auditory cues provide immediate feedback about the current task state, signaling incorrect responses, correct progression through the sequence, and reward availability. At the same time, each instrumental response occurs at a defined spatial location and is precisely timestamped together with its outcome. This allows different aspects of sequence performance to be quantified, including success rate, choice accuracy, response timing, and errors, while providing discrete behavioral events that can be aligned with electrophysiological recordings and targeted neural manipulations. It therefore provides a framework for investigating the neural mechanisms underlying sequential spatial memory and their causal modulation.

## Materials and Methods

### Animals

Fifty-three male Lister-Hooded rats (Charles River Laboratories, Germany) were used for the behavioral experiments. Rats weighed approximately 350–450 g at the beginning of the study and were housed in groups of four per cage under controlled temperature and humidity on a 12-h light/dark cycle (lights on 07:00–19:00 h), with water available ad libitum at all times. Cages contained poplar-wood bedding (Select Fine, SAFE, France) and environmental enrichment, including plastic tunnels (Rat Tunnel, Animalab, Poland), wooden gnawing blocks (Block Large, SAFE, France), cotton rolls (R-Roll, SAFE, France), and PVC hiding tubes (110 × 250 mm, Pipelife Polska S.A., Poland). Rats received a standard maintenance diet (Rodentia Basic, Agropol, Poland) and were food-restricted during behavioral training and testing, with body weight maintained at a minimum of 85% of their initial free-feeding weight. Animals were trained five days per week; food obtained during behavioral sessions was supplemented with the maintenance diet as required, while standard food was available ad libitum on weekends. Rats were regularly handled and habituated to the experimenters before behavioral training.

### Ethics

All experimental procedures were approved by the Local Ethics Committee for Animal Experiments in Bydgoszcz, Poland (Resolution No. 31/2023, 19 September 2023, including subsequent amendments) and were conducted in accordance with applicable Polish and European legislation governing the use of animals for scientific purposes. Every effort was made to minimize animal suffering and distress and to ensure appropriate animal welfare throughout the experiments.

### Hardware and apparatus

The animal performed a sequential spatial memory test in a custom-designed square open-field arena (Fig. 1). The apparatus was constructed from 3-mm-thick black acrylic (Plexiglas), with the matte surface facing the interior of the arena to minimize reflections. The internal floor area measured 640 × 640 mm and the external footprint was approximately 646 × 646 mm. The arena walls were 570 mm high, while the behavioral floor was elevated by 70 mm to accommodate push-button switches and cables, resulting in an effective wall height of 500 mm above the floor. Three walls formed the fixed body of the arena, whereas the fourth wall was removable and interchangeable. The removable wall and floor were designed both to facilitate cleaning and maintenance and to permit rapid reconfiguration of the apparatus. In particular, the interactive floor and wall could be replaced with corresponding blank components, allowing electrophysiological recordings to be performed either in the complete interactive Switchboard environment, containing response buttons and reward, auditory and visual cues, or in a conventional empty open field while maintaining the same arena geometry and allocentric spatial reference frame. For applications requiring additional escape prevention, particularly in high-throughput configurations incorporating multiple adjacent arenas, an optional transparent 3-mm-thick acrylic cover (649 mm wide) was designed. The cover incorporated an array of ventilation openings arranged at 50-mm centre-to-centre spacing across a 315-mm-wide central region, allowing continuous ventilation while preventing animals from escaping the arena (CorelDRAW design files for the described custom-fabricated components are provided in the accompanying repository: https://github.com/DeepBrainLab-PG/switchboard-test and https://doi.org/10.6084/m9.figshare.c.8785329).

**Figure 1.**
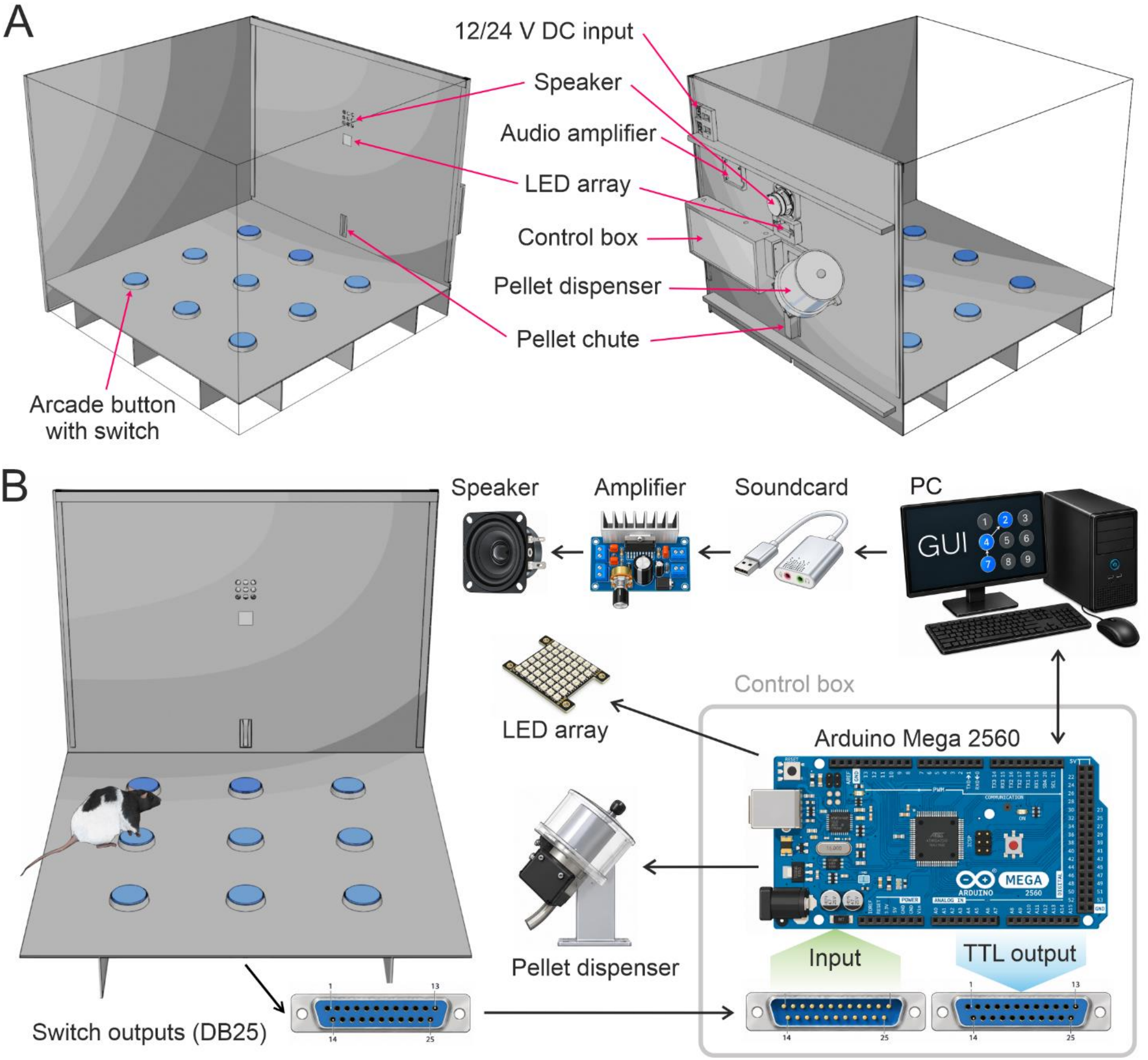
Switchboard Test apparatus and electronic control system. **(A)** Three-dimensional views of the custom-designed open-field arena with a removable floor containing nine arcade push buttons arranged in a 3 × 3 grid and an interchangeable interactive wall. The wall incorporates a loudspeaker, LED array, and pellet outlet, while the external surface accommodates the control electronics, audio amplifier, pellet dispenser, and 12/24 V DC power inputs. **(B)** Schematic of the electronic connections and apparatus control. The nine floor switches connect through a DB25 interface to an Arduino Mega 2560 housed in the external control box. The Arduino monitors button presses, controls reward delivery and visual feedback, and provides TTL event outputs through a second DB25 interface for synchronization with external recording systems. A PC communicates with the Arduino via USB and runs the graphical user interface (GUI), controls task configuration, plays auditory feedback through a USB sound card and amplifier, and records behavioral events. Arrows indicate signal and control connections between components.

The removable interactive floor consisted of a 640 × 640 × 3 mm acrylic plate elevated 70 mm above the base of the apparatus and supported by an acrylic reinforcing grid. The space beneath the floor accommodated the button mechanisms, electrical connections, and associated wiring. Nine floor-mounted arcade push buttons (flat blue arcade push button, 60 mm diameter, Botland, Poland) were arranged as a regularly spaced 3 × 3 array. Buttons were spaced 175 mm apart center-to-center, with the centers of the outer buttons positioned 145 mm from the walls. The acrylic floor contained 25-mm-diameter mounting openings for the button mechanisms, while the exposed button caps were approximately 60 mm in diameter. Each button incorporated an individually controllable LED used as a light cue in selected stages of training.

The main external spring of each button was removed, and the commercial switch mechanism was modified to permit activation by only a small fraction of the rat’s body weight. The original internal coil spring was calibrated by controlled extension until the switch was activated by a directly applied load of approximately 50–75 g. Because of variability between individual commercial components, buttons and switches were selected for smooth and reliable operation. Correctly adjusted switches rapidly returned to their resting position after release and produced a distinct audible mechanical click. Regular cleaning of the interface between the button housing and moving components was essential to prevent friction and maintain reliable activation over hundreds of thousands of operating cycles. Switches were periodically checked. When a switch showed evidence of wear or no longer met the activation criterion, the complete matched switch/button assembly was recalibrated or replaced.

Electrical wiring from all nine button assemblies was routed beneath the elevated floor and terminated in a female 25-pin D-sub (DB25) connector (Allegro, Poland). This arrangement allowed the floor to be disconnected and removed as a single unit. The connector interfaced with a corresponding male DB25 breakout board (AliExpress, China), which provided the connection to the Arduino microcontroller housed in the control box mounted on the removable interactive wall. This arrangement allowed for rapid removal of the complete button floor for cleaning, maintenance, or replacement of individual switches, as well as quick substitution with the blank control floor without modification of the remainder of the apparatus.

The removable interactive wall was fabricated from the same 3-mm black matte acrylic and measured approximately 638 × 570 mm. Horizontal PVC reinforcing elements (580 × 25 × 10 mm) were bonded along their 10-mm-wide surface to the glossy external surface using epoxy adhesive. The outer side of the wall accommodated all electronics and peripheral components, including the control box containing the Arduino and DB25 breakout boards, food-pellet dispenser, loudspeaker, audio amplifier, LED array, and housings for standard 5.5 × 2.1-mm DC barrel power sockets, all mounted using custom nylon 3D-printed parts (STL files are available in the repository: https://doi.org/10.6084/m9.figshare.c.8785329). The complete interactive wall could be rapidly removed for maintenance or replaced with a blank wall for control recordings.

Apparatus control was based on an Arduino Mega 2560 microcontroller (Arduino Mega 2560, Arduino S.r.l., Italy) connected to a PC. The controller continuously monitored the nine floor switches and controlled the button LEDs, auditory feedback, wall-mounted LED matrix, and pellet dispenser. The control electronics were housed in a dedicated enclosure mounted externally to the interactive wall. The enclosure contained the Arduino Mega 2560 and two 25-pin D-sub breakout terminal boards. One DB25 interface connected the controller to the removable button floor, whereas the second provided digital event outputs for synchronization with external systems, in our case electrophysiological recording and stimulation systems. The latter generated TTL event markers corresponding to behaviorally relevant events, including individual button activations, reward delivery, and all auditory and visual cues. These signals could be acquired together with electrophysiological recordings through a DaqUSB interface (DaqUSB, Axona Ltd, UK), as employed in previous studies (Jankowski et al., 2014, 2015; Jankowski and O’Mara, 2015), or through other acquisition systems, providing a common temporal reference for behavioral events, electrophysiological recordings, DBS, and other simultaneously acquired data streams. The DB25 connections used 25-pin D-sub male breakout terminal boards (G2 25-pin D-sub male port solderless PCB terminal adapter, AliExpress, China) and standard DB25 cables (Allegro, Poland).

Rewards were delivered through a single outlet located in the interactive wall. A precision pellet dispenser (45-mg Precision Pellet Dispenser, Model 80209A-45M, Campden Instruments, UK) was used to dispense 45-mg purified rodent tablets (5TUL, catalogue no. 1811155, TestDiet, USA) following successful completion of the trials. A custom-designed, nylon 3D-printed pellet outlet/chute was positioned centrally in the interactive wall, with its lower edge 10 mm above the floor. The chute was designed to reduce the velocity of dispensed pellets, allowing them to fall directly onto the floor near the outlet. This configuration was specifically developed for rats implanted with chronic electrodes and connected preamplifiers to minimize mechanical sources of electrical noise during reward collection, compared with conventional recessed or bowl-based reward receptacles.

Auditory feedback was delivered through a full-range loudspeaker (FR58, 4 Ω, Visaton, Germany) driven by one channel of a Class-AB audio amplifier (TDA7377 module, Mikrobot, Poland) connected to a USB sound card (Y-247A, UNITEK, China). Activation of each floor button triggered a unique 800-ms naturalistic sound obtained from Pond5 (https://www.pond5.com/), with the sound assigned to each button remaining constant throughout all experiments. Dolphin vocalizations were assigned to buttons 1, 4, and 7; exotic frog calls to buttons 2, 5, and 8; and cricket sounds to buttons 3, 6, and 9. A separate dolphin vocalization signaled successful trial completion and reward delivery, whereas a distinct 800-ms error sound signaled an incorrect response and terminated the current sequence attempt.

The complete audio system was calibrated in situ in the experimental arena. Sound pressure level was measured at a reference position 5 cm above the central floor button, and all button, reward, and error sounds were individually amplitude-adjusted in Audacity to achieve an equivalent A-weighted sound pressure level of approximately 60 dB(A). Calibration was performed using an SVAN 979 sound level meter and an SV 36 acoustic calibrator, with each corrected sound measured three times. The resulting mean sound pressure levels ranged from 59.5 to 60.9 dB(A), while the background sound level was 41.5 dB(A). Following calibration, the amplifier gain control was fixed to maintain consistent sound levels across experiments.

Visual reward feedback was provided by an individually addressable 8 × 8 RGB LED matrix (Adafruit DotStar High Density 8 × 8 Grid, Product ID 3444, Adafruit Industries, USA), measuring 25.4 × 25.4 mm and mounted on the interactive wall using custom 3D-printed parts (STL file: [link to STL folder]). The matrix was positioned behind a transparent window flush with the inner surface of the interactive wall, maintaining a continuous wall surface within the arena. During reward delivery, all 64 LEDs were simultaneously illuminated in green, providing a salient visual cue signaling successful trial completion. This wall-mounted reward cue was distinct from the LEDs integrated into the floor buttons, which guided acquisition of the spatial response sequence.

Custom 3D-printed mounting parts were bonded to the outer surface of the interactive wall using epoxy adhesive, and the electronic and mechanical components were attached to these mounts with 3-mm screws. Four 12 × 3 mm screws were used for the loudspeaker mount, three 12 × 3 mm screws for the audio amplifier, two 16 × 3 mm screws for the pellet dispenser, and four 12 × 3 mm screws for the cable mount. Universal DC power terminal sockets (Allegro, Poland) for the pellet dispenser (24 V) and audio amplifier (12 V) were bonded directly to the wall.

For behavioral experiments, standard switched-mode DC power supplies were used. During electrophysiological recordings, the pellet dispenser was powered by two 12-V 7-Ah batteries (Acumax AM 7-12, EMU, Poland) connected in series to provide 24 V, whereas the audio system was powered by a dedicated 12-V DC power supply (MDR-60-12, 12 V/5 A, Mean Well, Taiwan). In contrast to the standard DC power supplies, this configuration produced no observable power-related electrical interference in the electrophysiological recordings.

Video tracking. Animal behavior was recorded using an overhead camera positioned above the arena. For behavioral experiments, a 4K USB color camera with a 5–50-mm varifocal lens (ELP-USB4KHDR01-MFV, Shenzhen Ailipu Technology Co., Ltd., China) was used. The arena was illuminated using a dimmable fluorescent ring light (Ring Light, 45 W, Allegro, Poland). For experiments combined with electrophysiological recordings, an infrared-sensitive HD camera (VK2-1080BXDNe, Vista CCTV, UK) was used. Its analogue video output was routed through the DaqUSB interface (DaqUSB, Axona Ltd, UK), where the image was cropped to the arena region of interest, and subsequently passed to an AHD/TVI/CVI-to-USB video capture device with BNC input (AliExpress, China) for digitization and transfer to the recording PC. In both configurations, video was captured and stored on the PC using OBS Studio software.

Before training in the main apparatus, rats were initially shaped to press and release an arcade push button in a dedicated shaping box containing a single button. The box measured 260 × 470 × 160 mm (W × L × H) and was constructed from 3-mm acrylic, with black side and rear walls and a transparent sliding front wall (Supplementary Fig. S1). An optional removable transparent 3-mm acrylic cover incorporating ventilation openings and a retaining rim was used to prevent animals from leaving the box. The button was calibrated as described for the apparatus floor and controlled by an Arduino UNO microcontroller (Arduino S.r.l., Italy). The button LED remained illuminated until the rat pressed the button; upon activation, the LED was switched off for 1 s before being illuminated again. Each successful press-and-release response was manually rewarded by the experimenter with an individual piece of puffed wheat cereal (KANGUS®, Nestlé, Poland), delivered through a custom nylon 3D-printed reward chute mounted on the right side of the box at approximately the animal’s head level. CorelDRAW fabrication files for the shaping box are provided in the accompanying repository (https://doi.org/10.6084/m9.figshare.c.8785329).

### Software and control system

The Switchboard Test was controlled by firmware running on the Arduino Mega 2560 and a host application running on the PC. The firmware was written in C++ and compiled and uploaded with the Arduino Cloud Editor (Arduino S.r.l., Italy), using the Adafruit DotStar, DotStarMatrix and GFX libraries, and executed the task in real time. The host application (Python 3.12.7 with Tkinter/Tk 8.6.14, pySerial 3.5, pygame 2.6.1 and websocket-client 1.8.0; Windows 10 Pro) provided the graphical user interface (GUI), played the sounds, controlled video recording and stored the data. The two communicated over USB serial at 19,200 baud using plain-text messages. At the start of a session, the host sent the complete task configuration in a single command, followed by a start command. The controller then ran the task autonomously while the host received and logged events, so that task timing did not depend on the PC.

Experiments were configured in the GUI as named protocols stored in a JSON file. A protocol defined the target sequence as an ordered list of button numbers, with up to three alternative sequences that were rewarded equally. It also defined whether response order was enforced, whether button LEDs indicated the next target, LED brightness, the number of pellets per reward, the sound assigned to each button, to errors and to reward, whether sounds and the visual reward cue were enabled, and session duration. All training stages and experimental conditions described below were therefore obtained by selecting or editing a protocol, without modifying the firmware. For each session the experimenter entered the animal identifier and session number, and the complete configuration was saved with the data.

Task logic was implemented as a non-blocking state machine. The nine switch inputs were read on every pass of the main loop and a press was registered on switch closure. Repeated closures of the same button within 1,800 ms were ignored unless another button had been activated in between. Each registered press was compared with the currently expected element of the target sequence. A correct press triggered the sound of that button and advanced the sequence. An incorrect press triggered the error sound, reset the sequence and immediately started a new trial. After the final correct press, the controller waited 1,000 ms, triggered the reward sound, waited a further 1,200 ms and then released the programmed number of pellets, sending one 40-ms command per pellet at 340-ms intervals. The LED array was illuminated from the first pellet command until 2,000 ms after the last, after which the next trial began. Button presses were not registered between sequence completion and the start of the next trial (Supplementary Fig. S2). Sounds were played by the host on receipt of the corresponding event message, through a single playback channel, so that a new sound replaced one still playing. Because sounds were played by the PC, audio playback began 120 ± 25 ms (mean ± SD; n = 17 presses) after the button press.

Every event was timestamped by the controller with 1-ms resolution relative to session start: trial start and end, button press and release with button identity, sound identity, sequence completion, reward-sound onset, number of pellets dispensed, and illumination of the reward cue. Events were transmitted to the host, which added its own clock time and wrote one row per event to a CSV file headed by the animal identifier, session number, date, protocol name, and full configuration. Controller timestamps were used for all behavioral intervals.

For synchronization with electrophysiological recordings, the controller generated a 2-ms TTL pulse on a dedicated output line for each press of each of the nine buttons, for reward-sound onset, for error-sound onset, and for trial start. These signals were recorded through the DaqUSB interface. Video was acquired as a separate data stream for additional analyses. Trial information was embedded in the video by two LEDs in the camera’s field of view: one marked each trial start (150-ms flash), and one provided a continuous 2-Hz reference. Recording in OBS Studio (version 32.1.2) was started and stopped from the GUI through the obs-websocket interface.

Timing was verified on recorded data. In a test recording covering all twelve marker channels, the identity of every marker matched the logged event, and marker timing agreed with the controller timestamps to within 1 ms, the resolution of the acquisition system. Across 933 sessions the reward sound was triggered 998–1,001 ms after sequence completion (n = 121,647). PC clock times were stored for reference only; because event markers were recorded directly by the acquisition system, no alignment between the controller and PC clocks was required. Firmware, host application, protocol files, and analysis scripts are available on GitHub: https://github.com/DeepBrainLab-PG/switchboard-test and representative data at Figshare: https://doi.org/10.6084/m9.figshare.c.8785329.

### Behavioral shaping and training protocol

Before conditioning in the main apparatus, rats were trained to associate pressing and releasing an arcade push button with food reward using the dedicated shaping box described above (see Hardware and apparatus). Each press-and-release cycle of the illuminated button was manually rewarded with a small piece of puffed wheat cereal (KANGUS®, Nestlé, Poland), and the button LED was switched off for 1 s following each activation. Shaping continued until rats reliably operated the button, typically reaching around 250 press-and-release cycles (range, 150–450) during approximately 45-min sessions. This stage usually required 3–4 consecutive days.

All 53 rats underwent this initial shaping procedure. Of these, 45 constituted the main cohort trained using the standard apparatus configuration with a fixed reward location at the interactive wall. All 45 rats were trained on the 7 → 4 → 2 sequence. Subsets of this cohort were subsequently tested under additional experimental conditions: eight rats were trained on the alternative 7 → 5 → 3 sequence, 28 underwent sequence extension by insertion of an additional button in the middle (7 → 4 → 5 → 2), 28 underwent sequence extension by addition of a button at the end (7 → 4 → 2 → 1), eight were transferred from the fixed to a random reward-location condition while performing 7 → 4 → 2, and eight underwent pharmacological validation with saline and scopolamine. Additional subsets were used for the auditory-feedback (n = 37) and non-food-restricted (n = 27) controls. These subsets were not mutually exclusive, and individual animals could participate in more than one experimental condition. The remaining eight rats constituted a separate cohort trained with random reward-delivery locations in a configuration without the interactive wall, reward chute, LED array, or wall-mounted loudspeaker, and were tested with both the 7 → 4 → 2 and 7 → 5 → 3 sequences.

Following shaping, rats assigned to the standard fixed-reward protocol were introduced to the complete Switchboard apparatus containing the 3 × 3 array of nine buttons (Figs. 1 and 2). Daily training sessions lasted 50 min. During the initial stage, termed early training, activation of any of the nine buttons was rewarded with one 45-mg food pellet, followed by the reward-delivery sound accompanied by the visual reward cue displayed on the LED array of the interactive wall. The number of rewarded buttons was then progressively reduced across successive sessions. Button 2, located closest to the reward outlet, was deactivated first, followed by buttons 1 and 3, the remaining buttons of the middle row, and subsequently buttons 9 and 8, until only button 7 remained rewarded. Pressing a deactivated button produced the error sound and no reward. Responding to button 7 alone was maintained for several sessions until stable performance was achieved. This progressive reduction from nine rewarded locations to button 7 constituted the early-training stage illustrated in Fig. 2A. The minimum trial duration (5,220 ms) allowed for a maximum of approximately 575 single-reward trials per 50-min session.

**Figure 2.**
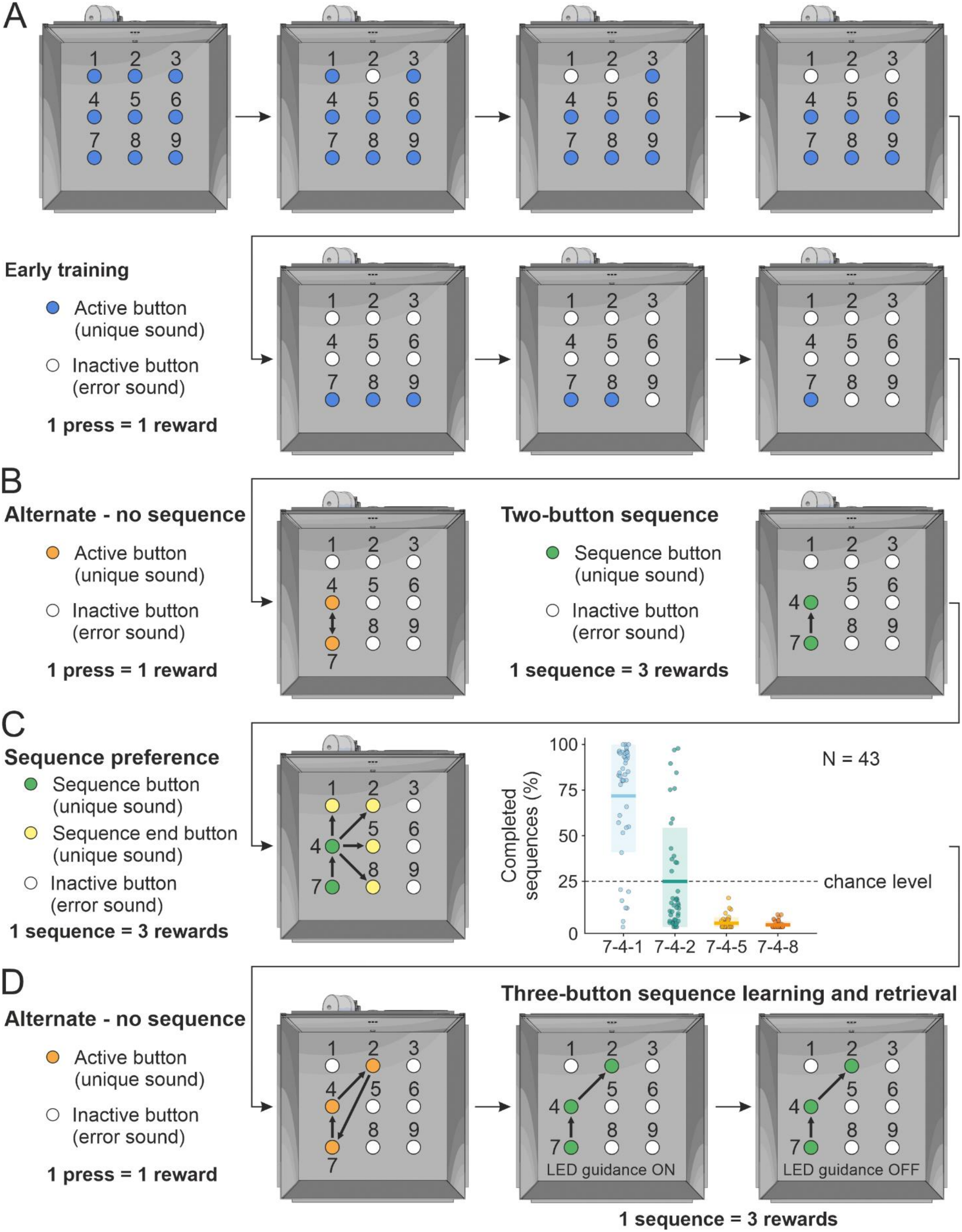
Behavioral training protocol. **(A)** Early training, during which the number of individually rewarded buttons was progressively reduced from nine to one (button 7). **(B)** Two-button training, beginning with alternating no-sequence presses of buttons 7 and 4 (7, 4, 7, 4…), with each correct press rewarded with one pellet, followed by acquisition of the 7 → 4 sequence (three pellets per completed sequence). **(C)** Sequence preference test, in which rats could complete the learned 7 → 4 sequence by selecting one of four neighboring buttons (1, 2, 5, or 8). The plot shows the percentage of completed sequences ending at each button (n = 43 rats); the dashed line indicates the chance level (25%). **(D)** Three-button training, progressing from alternating reinforcement of buttons 7, 4, and 2 to LED-guided acquisition and subsequent unguided retrieval of the complete 7 → 4 → 2 sequence. Colored circles indicate active or sequence buttons, whereas white circles indicate inactive buttons. Incorrect responses triggered an error sound; active buttons produced their assigned auditory feedback.

Before introduction of a two-button sequence, rats underwent one session of an alternating protocol, in which successive single-pellet rewards were obtained by alternating between buttons 7 and 4 (7, 4, 7, 4, 7, 4…). On the following day, the contingency was changed to require completion of the two-button sequence 7 → 4, for which three pellets were delivered (Fig. 2B). Rats generally acquired this contingency during the first session, after which performance was consolidated and refined over approximately four daily sessions.

To select the final three-button target sequence, we first tested rats’ spontaneous preferences for extending the already learned 7 → 4 sequence. A reward of three pellets was delivered after completion of any of the four possible extensions to a neighbouring button: 7 → 4 → 1, 7 → 4 → 2, 7 → 4 → 5, or 7 → 4 → 8. The animals showed a pronounced preference for 7 → 4 → 1, whereas 7 → 4 → 2 represented an intermediate option that was spontaneously preferred by a smaller subset of animals, while 7 → 4 → 5 and 7 → 4 → 8 were rarely selected (Fig 2C). We therefore selected 7 → 4 → 2 as the principal target sequence because it represented an intermediate level of spontaneous preference rather than either the most strongly preferred or rarely selected extension.

Acquisition of the three-button sequence began with an alternating protocol in which buttons 7, 4, and 2 were activated in a repeating order, with each individual response rewarded with a single pellet (7, 4, 2, 7, 4, 2…). Rats were subsequently required to execute the complete 7 → 4 → 2 sequence to obtain three pellets. During initial acquisition, the LEDs incorporated into the target buttons provided visual guidance. The guidance was subsequently removed, requiring rats to reproduce the complete sequence from memory. The training scheme therefore progressed from guided sequence acquisition to unguided retrieval (Fig. 2D). The contribution of button illumination was additionally assessed by comparing performance with and without LED guidance (Supplementary Fig. S3), confirming that illumination was not required for successful performance acquisition. The final retrieval stage was consequently performed without guiding button LEDs. An example of an expert rat performing the target sequence from memory is provided in Video 1. The minimum trial duration for a correctly completed three-button sequence (6,820 ms; Supplementary Fig. S2) allowed for a maximum of approximately 440 trials per 50-min session, corresponding to 1,320 45-mg pellets. The observed maximum food intake in a single session was 639 pellets.

Several additional sequence configurations were used to assess how rats adapted to changes in the learned sequence while retaining the same general reinforcement rules. In rats proficient in 7 → 4 → 2, the sequence was extended either by inserting an additional response in the middle (7 → 4 → 5 → 2) or by adding a response at the end (7 → 4 → 2 → 1). A spatially distinct diagonal sequence, 7 → 5 → 3, was acquired through an analogous progression comprising 7 → 5 training, alternating 7, 5, 3 reinforcement, and subsequent acquisition of the complete 7 → 5 → 3 sequence. These manipulations allowed sequence length and spatial configuration to be varied while preserving the general structure of the task.

To determine whether performance depended on a fixed reward location, rats were tested with a spatially variable reward location, either from the beginning of training or after training with the standard interactive wall. For this test, the interactive wall was positioned outside and above the arena, and pellets were delivered through an inclined guide toward the center of the arena, where they dispersed to variable locations. The loudspeaker was repositioned accordingly, and the wall-mounted visual reward cue was removed. Thus, successful sequence completion remained associated with food delivery, but the location at which the pellet was ultimately obtained was no longer spatially fixed (Supplementary Fig. 4). This condition was tested in a separate cohort of eight rats trained with variable reward locations from the beginning, using the 7 → 4 → 2 and 7 → 5 → 3 sequences, and in eight rats from the main cohort that had previously mastered 7 → 4 → 2 with a fixed reward location. Representative trajectories from high-performing sessions under each configuration are shown in Supplementary Fig. S5. Videos demonstrating sequence retrieval under each experimental condition are available in the project repository at Figshare: https://doi.org/10.6084/m9.figshare.c.8785329.

Finally, two additional behavioral controls were performed without changing the learned sequence contingency. In the no-sound condition, all auditory feedback was disabled while rats retrieved an already learned sequence. In the no-food-restriction condition, rats had ad libitum access to food in their home cages before testing, allowing performance without hunger induced by food restriction to be assessed. These controls assessed whether successful sequence retrieval depended on auditory feedback or hunger induced by food restriction.

### Pharmacological validation

To determine whether performance in our task depended on spatial memory, eight rats proficient in the 7 → 4 → 2 sequence were tested following administration of scopolamine hydrobromide trihydrate (S0021, Tokyo Chemical Industry, Japan) at six different doses. Scopolamine is a muscarinic acetylcholine receptor antagonist commonly used to induce temporary impairments of spatial memory and learning in rodents (Okaichi and Jarrard, 1982; Okaichi and Okaichi, 2000; Janas et al., 2005; Jalkanen et al., 2007; Pitsikas, 2009).

Scopolamine was dissolved in sterile physiological saline. A stock solution of 0.25 mg/ml was prepared under sterile conditions in a laminar flow cabinet, transferred to sterile test tubes, and stored refrigerated and protected from light. Working solutions were prepared from this stock at concentrations of 0.25, 0.125, 0.05, 0.035, 0.025, and 0.015 mg/ml. Scopolamine or saline was administered subcutaneously at a volume of 1 ml/kg, 30 min before the start of a standard 50-min behavioral session, using sterile 1-ml syringes fitted with 0.33 × 12 mm needles. Injections were performed with minimal physical restraint, facilitated by the small needle diameter, to minimize handling-related stress. At an injection volume of 1 ml/kg, the respective scopolamine concentrations corresponded to doses of 0.25, 0.125, 0.05, 0.035, 0.025, and 0.015 mg/kg. The initial dose of 0.25 mg/kg was selected based on previous studies demonstrating scopolamine-induced impairment in behavioral memory tasks in rats (Okaichi and Jarrard, 1982; Okaichi and Okaichi, 2000; Janas et al., 2005; Jalkanen et al., 2007; Pitsikas, 2009).

Baseline performance was calculated as the mean of four standard 7 → 4 → 2 sequence-retrieval sessions preceding the first scopolamine treatment. On the following day, rats received the first scopolamine injection and were tested 30 min later using the same 7 → 4 → 2 retrieval protocol. Because the initial 0.25 mg/kg dose produced a strong behavioral effect, subsequent treatments used lower doses to characterize the dose-response relationship. The median interval between scopolamine treatments was 5 days to allow for drug washout. Recovery was verified by at least one standard 7 → 4 → 2 sequence-retrieval session between each treatment, with three retrieval sessions following the highest dose, to minimize the influence of one treatment on the subsequent test. A saline injection (1 ml/kg, s.c.) served as the vehicle control and was followed 30 min later by the same behavioral test.

### Data acquisition and processing

Each session produced one raw CSV file written by the host application. The file began with header rows containing the animal identifier, session number, date, host-computer identifier, protocol name and complete task configuration. Each following row held one message from the controller together with the PC clock time at which it was received. Messages carried the controller timestamp in milliseconds from session start (1-ms resolution) and reported the following events: session start, trial start and trial end (both numbered), button press and button release with button identity, the sound triggered by a correct press, the error sound, sequence completion, reward-sound onset, the programmed number of pellets and illumination of the reward cue.

A session was defined as one continuous recording of one animal on one day, lasting the programmed duration (usually 50 min), and was identified by animal identifier, session number and date, which also formed the file name. A trial was defined as the interval between a trial-start message and the trial-end message with the same number. A trial ended either with reward, after the complete target sequence had been produced, or at the first incorrect press, which immediately started the next trial. Every unrewarded trial therefore contained exactly one incorrect press, preceded by zero to L − 1 correct presses for a target sequence of length L.

Raw files were converted to a processed event table by a custom Python application with a graphical user interface, which processed single files or whole folders in batch. For each session the application also generated a review document, saved as PDF and PNG files alongside the processed data, containing a trial summary, the spatial distribution of presses across the 3 × 3 button grid, press counts over the course of the session and a 9 × 9 matrix of transitions between consecutive presses. These reviews were used to inspect each session after recording. Rows preceding the session-start message and diagnostic lines without a controller timestamp were discarded. Each remaining event was assigned to its trial, and the processed table contained one row per event with the trial number, the identity of the button pressed, the sound played, reward and pellet count, error flag and trial duration, in addition to the original timestamps and session metadata. The response sequence of each trial was reconstructed as the ordered list of button presses with their controller timestamps. Each press was classified as correct or incorrect by comparison with the element of the target sequence expected at that point, the target sequence being read from the configuration stored in the same file. A transition was defined as a pair of consecutive presses within a trial, and the inter-press interval as the difference between their controller timestamps. Because the controller ignored repeated closures of the same button within 1,800 ms and did not register presses during the reward phase, such responses did not appear in the event stream.

Before analysis, all session files were inventoried. Duplicate files were identified by SHA-256 checksum and files were grouped by configured target sequence and animal. For every file the configured target sequence was compared with the sequences that were actually rewarded, and files with inconsistencies were flagged, reviewed manually and retained. Flagged inconsistencies included presses logged outside a trial, a mismatch between configured and rewarded sequence, and different content for the same animal, date and session. Automated checks were then applied to all processed session files (n = 4504). Controller timestamps were non-decreasing in 4,504 sessions, 99.95% completed trials had exactly one outcome and none had more than one, and the numbers of sequence-completion and reward-sound messages agreed in every session to within the one trial interrupted at session end.

Raw and processed data were stored as CSV files. Processing and analysis were performed in Python 3.12.7 with pandas 2.2.2, NumPy 1.26.4, SciPy 1.13.1, Matplotlib 3.9.2, seaborn 0.13.2 and Plotly 5.24.1. Processing scripts and representative raw and processed session files are openly available (see Code and data availability). The complete dataset is available from the corresponding author upon reasonable request.

### Final behavioral dataset

The final dataset comprised 1,580 behavioral sessions collected from 53 rats performing four spatial sequences: 7 → 4 → 2, 7 → 5 → 3, 7 → 4 → 5 → 2, and 7 → 4 → 2 → 1. The main cohort consisted of 45 rats (IDs 1, 3–9, 12, 14–23, 25–28, 30–35, 1A–12A, and 17A–20A), while a separate cohort of eight rats (13A–16A and 21A–24A) was trained with spatially variable reward locations.

The main dataset included 810 sessions of 7 → 4 → 2 acquisition (45 rats, 18 sessions each), 64 sessions of 7 → 5 → 3 (8 rats, 8 sessions each), 216 sessions of 7 → 4 → 5 → 2 (28 rats, 2–8 sessions each), and 219 sessions of 7 → 4 → 2 → 1 (28 rats, 5–8 sessions each). The separate random-reward cohort contributed 64 sessions of 7 → 4 → 2 and 64 sessions of 7 → 5 → 3 (8 rats, 8 sessions per sequence).

Pharmacological validation was performed in eight rats (1A–4A and 9A–12A), contributing 143 sessions, including 87 baseline sequence-retrieval sessions (10–11 per rat), eight saline-control sessions, and 48 scopolamine sessions covering six doses (0.015–0.25 mg/kg; one session per rat per dose).

### Behavioral measures and sequence analysis

Each behavioral session produced a time-stamped event log containing one row per button press, including the identity of the button pressed (1–9, arranged in a 3 × 3 grid), the Arduino timestamp in milliseconds, trial-boundary markers (trial_begin_number, trial_end_number), and a reward flag recorded on the trial-end row of each successfully completed trial. The target sequence was read separately for each session, allowing the definitions below to be applied to sequences of different lengths.

### Sequence stage and press classification

Let the target sequence be s = (s₁,…, sL), where L is the sequence length. Within each trial, the stage of a press was defined as

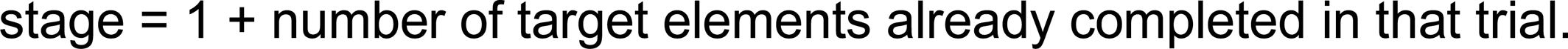

Thus, a press occurred at stage k when elements s₁,…, sₖ₋₁ had been completed in the correct order and sₖ was the currently required response. A press was classified as correct when it matched sₖ at its corresponding stage.

Buttons were classified relative to the target sequence as on-path, comprising the m = |{s₁,…, s_L}| distinct buttons appearing anywhere in the target sequence, or off-path, comprising the remaining 9 − m buttons. Note that m ≤ L, with equality when the sequence contains no repeated button; all sequences used in here satisfy m = L, but the definitions below hold for sequences in which a button recurs (e.g. 7 → 3 → 7 → 3 → 7, for which L = 5 and m = 2).

Let O = {1,…, 9} \ {s₁,…, s_L} be the set of off-path buttons, with |O| = 9 − m. A press of button b at stage k is

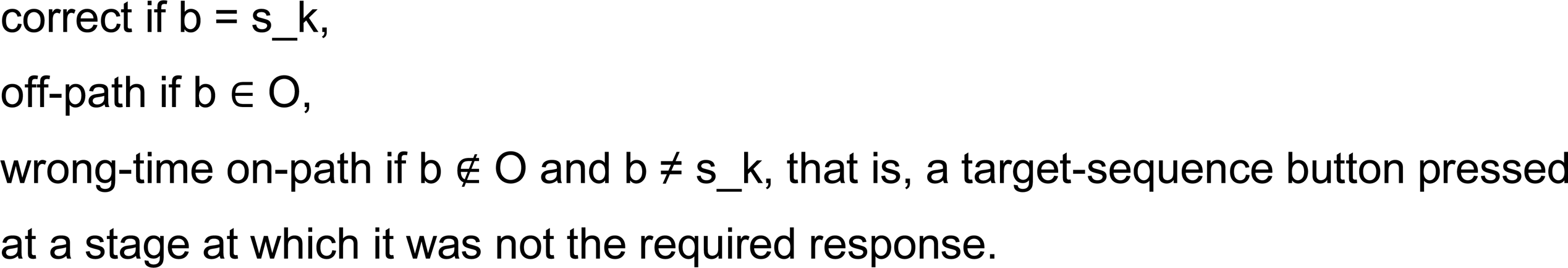

Incorrect presses were therefore divided into two classes: off-path presses and wrong-time on-path presses, defined as presses of an on-path button at a stage at which that button was not the required response. This distinction was used in the calculation of the error measure E.

For a single session, the following notation was used: N, total number of presses at stages 1…L; n_corr, number of correct presses; n_wrongtime, number of wrong-time on-path presses; R, number of rewarded (successfully completed) trials; F, number of failed trials; g, number of off-path presses; and s, number of correct presses occurring within failed trials (“stranded” correct presses), such that

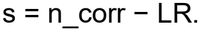

Every press was therefore classified as correct, off-path, or wrong-time on-path, giving

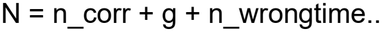

### Behavioral measures

**I. Correct press ratio (CPR)** quantified trial-level sequence-completion efficiency. Because every rewarded trial contained exactly L correct responses,

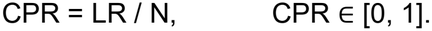

CPR reached 1 only when every press made during the session contributed to a successfully completed sequence.

**II. Correct-response probability (CRP_pw)** quantified press-level accuracy. Correct responses were pooled across all L sequence stages, such that each stage contributed in proportion to the number of presses made at that stage.

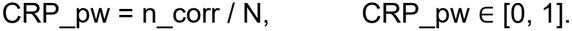

**III. Off-path error ratio (E)** quantified spatial-selection errors. The raw error ratio was defined as

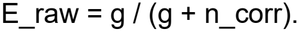

Wrong-time on-path presses were excluded from both the numerator and denominator; consequently, E_raw specifically reflected selection of locations outside the target sequence rather than errors in sequence ordering. As a ratio, E_raw was independent of session length and overall response rate.

To permit comparison among sequences of different lengths and compositions, E_raw was normalised to its expected value under uniform random button selection. At any stage exactly one button is the required response and 9 − m buttons are off-path, irrespective of stage. The chance-level error ratio was therefore

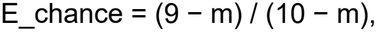

corresponding to 6/7 ≈ 0.857 for a sequence spanning three distinct buttons and 5/6 ≈ 0.833 for one spanning four. The reported error measure was

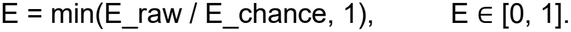

Accordingly, E = 0 indicated no off-path responses, whereas E = 1 represented chance-level or poorer spatial selection. This normalization allowed direct comparison of E across sequences of different lengths.

**IV. Inter-press interval (IPI)** quantified execution latency of the newly learned transition. For a sequence of length L, the measured transition was the final on-path pair sL−1 → sL: 4 → 2 for 7 → 4 → 2, 5 → 3 for 7 → 5 → 3, 2 → 1 for 7 → 4 → 2 → 1, and 5 → 2 for 7 → 4 → 5 → 2. Within each session, the arithmetic mean t of all qualifying transition intervals was calculated and transformed to the unit interval as

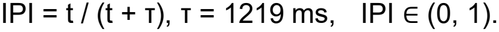

Higher IPI values therefore represented slower execution. The scaling constant τ was fixed as the pooled median of per-session median transition intervals across all cohorts, placing the transformation at 0.5 for a median-speed session. The constant served only to define the scale of the transformation.

#### Memory score (MS)

The four behavioral measures were combined with equal weighting into a composite Memory Score. Because lower values of E and IPI represented better performance, these measures entered the score as their complements:

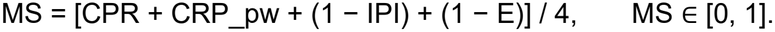

If the final on-path transition was never completed correctly within a session, no qualifying IPI could be calculated. In these cases, the (1 − IPI) component was assigned a value of 0. This occurred in 108 of 1,843 sessions (5.86%).

### Aggregation within and across sessions

The session constituted the primary unit for calculation of the behavioral measures, with all measures derived from the complete press record for that session. CPR, CRP_pw, and E were averaged across an animal’s sessions within a given experimental condition. For IPI, the median of the per-session means was used because the across-session latency distribution was right-skewed, with predominantly shorter intervals and a smaller number of long intervals. MS was subsequently calculated for each rat from the aggregated components, and group-level values were summarized as mean ± SD across animals.

Raw transition latencies at the group level were summarized as median and interquartile range because their across-animal distribution was right-skewed. The transformed (1 − IPI) component, being bounded and approximately symmetric, was summarized as mean ± SD, consistent with the other components of MS.

### Analytic bounds and internal validation

A trial terminates at the first incorrect press. Every failed trial therefore contains exactly one incorrect press and at most L − 1 correct presses. Writing N for the total presses in a session, R and F for the numbers of rewarded and failed trials, and s for the correct presses occurring within failed trials, this gives the following equality:

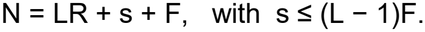

The definitions impose three analytic relationships between the behavioral measures, independently of any fitted model or parameter:

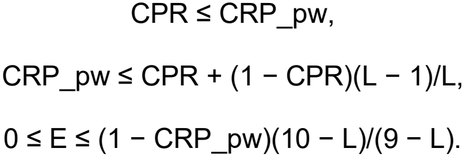

The first follows from s ≥ 0, because CPR = LR/N and CRP_pw = (LR + s)/N share the denominator N. The second follows by substituting the identity into s ≤ (L − 1)F: eliminating F gives sL ≤ (L − 1)(N − LR), that is s/N ≤ (L − 1)(1 − CPR)/L, and the bound is attained exactly when every trial fails on its final press. The third follows from g ≤ N − n_corr = F, since off-path presses are a subset of the incorrect presses; because E is the ratio g/(g + n_corr), which is increasing in g, substituting this maximum yields (N − n_corr)/N = 1 − CRP_pw, and normalisation to the chance level (9 − L)/(10 − L) gives the stated bound.

### Video data analysis

The position of the rat was estimated from the session videos with DeepLabCut 2.3.11 (Mathis et al., 2018; Nath et al., 2019), using a single-animal model. The software ran on TensorFlow 2.12.0 with CUDA 11.8 and cuDNN 8.6. Seven body points were labelled: the snout, left and right ear, tail base and three points along the spine (from the tail base to the shoulders). Two stationary marker LEDs driven by the controller were also labelled: a blue LED blinking continuously at 2 Hz, used to align video frames with the controller time, and a red LED flashing for 150 ms at the start of every trial, used to identify trial onsets in the video. To help the model generalise across animals and recording conditions, training frames were taken from sessions of several different rats, with 50 frames per video selected by k-means clustering. A MobileNetV2-1.0 network pretrained on ImageNet was trained on 95% of the labelled frames for 50,000 iterations with a batch size of 8 and then applied to all session videos. Training and inference were run on an NVIDIA GeForce RTX 4070 Ti GPU (12 GB).

Trajectories were reconstructed from the tracked body centroid of the rat. Only frames in which the tracked points were detected with a likelihood above 0.9 were retained. To remove stationary periods and small tracking jitter, frames in which the centroid position changed by 4 px or less from the previous retained frame were also excluded. The trajectory of each session was plotted as a continuous line connecting consecutive positions, with the positions of the nine buttons overlaid for spatial reference. For occupancy heatmaps, the positions of each session were binned on a 50 × 50 grid covering the arena and normalised to the fraction of session time spent in each bin. The maps were averaged across sessions and smoothed with a Gaussian kernel (σ = 2 bins), and occupancy is expressed as the percentage of session time per bin (Supplementary Fig. S5).

### Statistical analysis

The experimental unit is the individual animal and n denotes the number of rats throughout, never the number of sessions or presses. Measures were computed per session from its own press log. For between-condition comparisons each animal contributed one value per condition. For within-condition comparisons the repeated factor is session, dose or day and each animal contributes one value per level.

Normality of within-subject residuals (Shapiro-Wilk) and sphericity (Mauchly) were tested before selecting any test. Normality was rejected for all five measures in the training series (all p < 1 * 10⁻⁵) and sphericity was rejected in both the training and the scopolamine series (all p < 0.025). All inference was performed on ranks.

The design is repeated-measures in two ways. Within a condition, each animal is measured at every level of the repeated factor (18 training sessions, 8 doses, 8 sessions, or 6 control days). Between conditions, animals are shared: 9 of the 53 animals appear in one condition, 8 in two and 36 in three, and in every condition pair that shares animals the smaller group is entirely contained within the larger, so 7 of the 21 condition pairs are fully paired while 14 are independent. Complete within-subject designs were analysed with the Friedman test followed by Nemenyi all-pairs comparisons. Designs that are partly paired, or that contain incomplete blocks, were analysed with linear mixed models fitted to rank-transformed measures with the factor of interest as a fixed effect and animal as a random intercept. Friedman was not used for two-level comparisons, where it reduces algebraically to the sign test and discards effect magnitude.

Eight animals received all eight conditions (baseline, saline and six doses from 0.015 to 0.25 mg/kg), a complete within-subject design analysed with Friedman and Nemenyi. Baseline was computed per session and then averaged within the animal, so the comparison does not depend on the differing number of sessions per condition.

Each behavioural control (removal of auditory feedback; removal of food restriction) was compared with the animal’s own performance in the three preceding sessions on the same target sequence, verified from each session’s configuration record. The six resulting levels (three pre-control, three control days) were analysed with the rank-transformed mixed model, keeping the pre-control block as three levels rather than one so that baseline stability and the time course of any effect remain resolvable.

Associations between measures were quantified at session level within each condition using Spearman ρ as the primary statistic with Pearson r reported alongside. These are descriptive, bear on the redundancy of the composite’s components, and are not part of any multiple-comparison family.

Pairwise comparisons were corrected with the Holm-Bonferroni step-down procedure within each measure separately, each measure’s family being the complete set of contrasts for that analysis (21, 15, 28 or 153 pairs). Nemenyi p-values were not further corrected, as the studentized-range critical value already covers the full pairwise family.

No animal or session was excluded on the basis of performance and no outlier rule was applied. The inter-press-interval term is defined on the final on-path transition; when an animal completed no such transition in a session the value is undefined and was assigned the worst attainable value rather than treated as missing, because in every such cell the animal completed no rewarded trial at all, so the absence is itself the observation. Discarding these cells would remove precisely the worst sessions and make the highest doses appear to improve through survivorship. The Friedman test excludes listwise any animal missing a level, which removed 3 of 28 animals from each extended-sequence condition; the mixed-model analyses retain all animals, one reason both are reported.

Kendall’s W accompanies Friedman tests, the intraclass correlation accompanies mixed models. ICC is a property of the design rather than of the manipulation: it quantifies the between-animal variance that justifies the random intercept, while the likelihood-ratio χ² is the effect statistic. Pairwise contrasts are reported as signed standardised mean rank differences so both magnitude and direction are recoverable.

Software. Python 3.11.15 with NumPy 2.4.6, pandas 2.3.3, SciPy 1.17.1, statsmodels 0.14.6.

## Results

### Three-button sequence learning

To characterize acquisition of a three-button target spatial sequence (7→4→2), 45 rats were trained for 18 consecutive sessions in the standard arena configuration, yielding a total of 810 training sessions for analysis. Rats entered this training stage after mastering the two-button 7→4 sequence (see Materials and Methods). The three-button sequence was spatially arranged such that each successive response brought the rat closer to the interactive wall, which housed the reward dispenser, visual reward cue, and loudspeaker providing auditory feedback.

At this stage of the experiment, learning was quantified using four complementary behavioral measures. Correct press ratio (CPR) measured overall success rate, relating the number of presses required for successfully completed, rewarded sequences to the total number of button presses. Correct response probability (CRP) measured press accuracy, representing the proportion of responses that were correct for the current sequence stage, irrespective of whether the complete sequence was ultimately rewarded. Off-path error ratio (E) quantified spatial errors, specifically responses to buttons outside the target sequence, with higher values indicating poorer spatial selection. Finally, inter-press interval (IPI) quantified the execution latency of the newly learned transition. For the target 7→4→2 sequence, this corresponded to the 4→2 transition, with higher values indicating slower execution.

Across the 18 training sessions, rats showed significant improvements in overall performance (CPR) and press accuracy (CRP), accompanied by decreases in spatial errors (E) and execution latency (IPI) for the 4→2 transition (Fig. 3A). All four measures changed significantly across training (Friedman tests: CPR, χ²(17) = 184, W = 0.24; CRP, χ²(17) = 190, W = 0.25; E, χ²(17) = 85, W = 0.11; IPI, χ²(17) = 288, W = 0.38; all p < 0.0001). Nemenyi post-hoc comparisons further revealed distinct temporal profiles across the four measures. CPR and CRP improved progressively, with significant differences concentrated between the first three sessions and later sessions, while differences among later sessions were less frequent. In contrast, E decreased rapidly during the first session, with most subsequent comparisons being non-significant, indicating that the reduction in off-path spatial errors occurred predominantly at the beginning of 7→4→2 training. IPI showed the most prolonged improvement, with up to the first six sessions differing from a broad range of subsequent sessions, and significant changes extending further into training, indicating continued shortening of the 4→2 transition time after spatial errors and response accuracy had become comparatively stable (Fig 3B).

**Figure 3.**
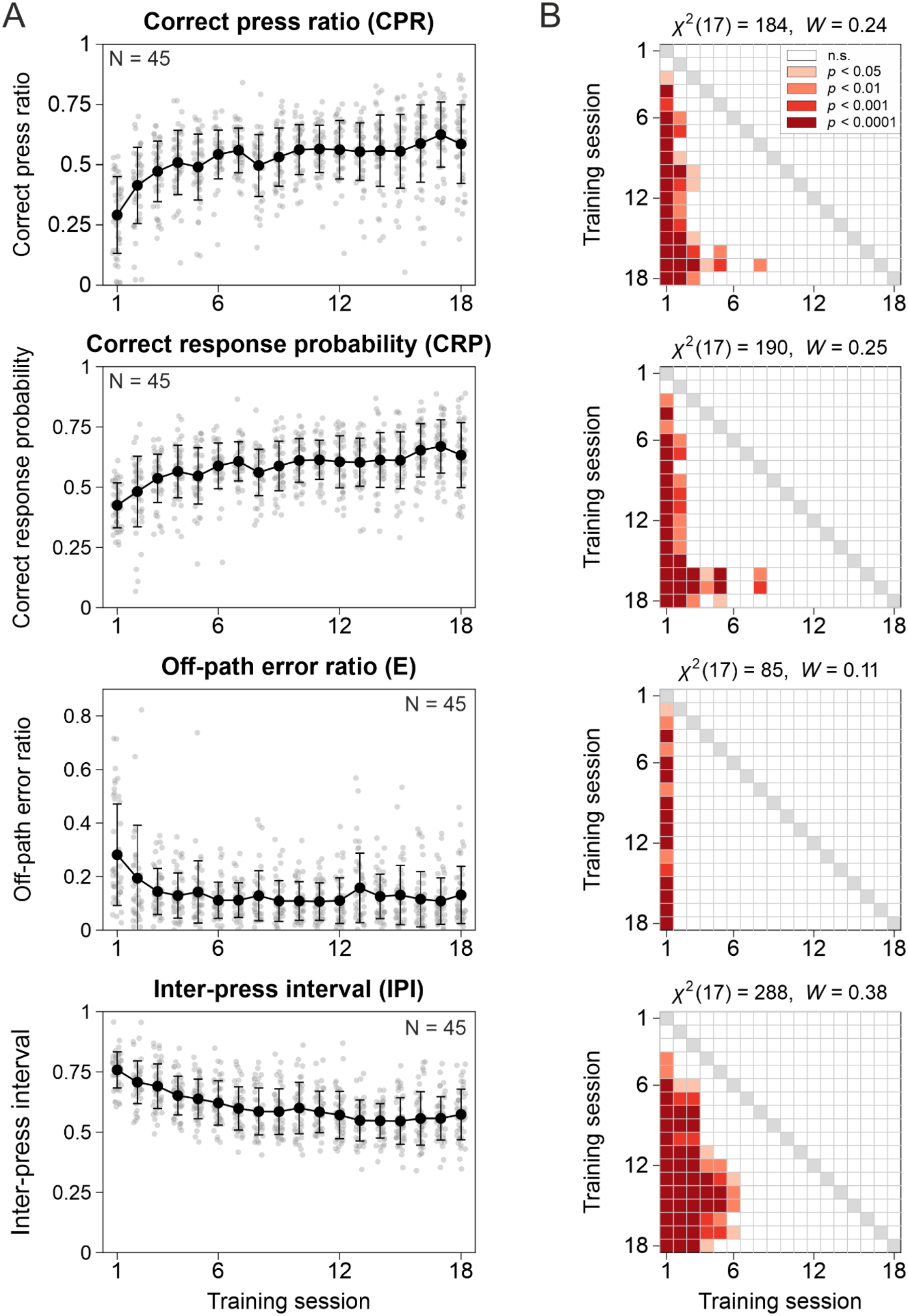
Acquisition of the three-button spatial sequence (7→4→2). **(A)** Changes in four behavioral measures across 18 training sessions in 45 rats: correct press ratio (CPR), correct response probability (CRP), off-path error ratio (E), and inter-press interval (IPI) for the 4→2 transition. **(B)** Matrices showing pairwise comparisons between training sessions using Nemenyi post-hoc tests following Friedman tests (all p < 0.0001). Significant differences are indicated in the matrices.

### Pharmacological impairment of sequential spatial memory in the task

To test whether performance in the task was sensitive to pharmacological impairment of spatial memory, eight rats proficient in the 7→4→2 sequence were tested following systemic administration of the muscarinic acetylcholine receptor antagonist scopolamine. Rats were tested after saline and six scopolamine doses ranging from 0.015 to 0.25 mg/kg, with their performance compared with baseline memory retrieval sessions.

Scopolamine produced a clear dose-dependent impairment across all four behavioral measures (Fig. 4A). Increasing doses of scopolamine progressively reduced overall performance (CPR) and press accuracy (CRP), while increasing spatial errors (E) and execution latency (IPI) of the 4→2 transition. All four measures differed significantly across conditions, with particularly strong effects for CPR, CRP, and E (Friedman tests: CPR, χ²(7) = 52, W = 0.92; CRP, χ²(7) = 50, W = 0.89; E, χ²(7) = 48, W = 0.86; IPI, χ²(7) = 31, W = 0.56; all p < 0.0001).

**Figure 4.**
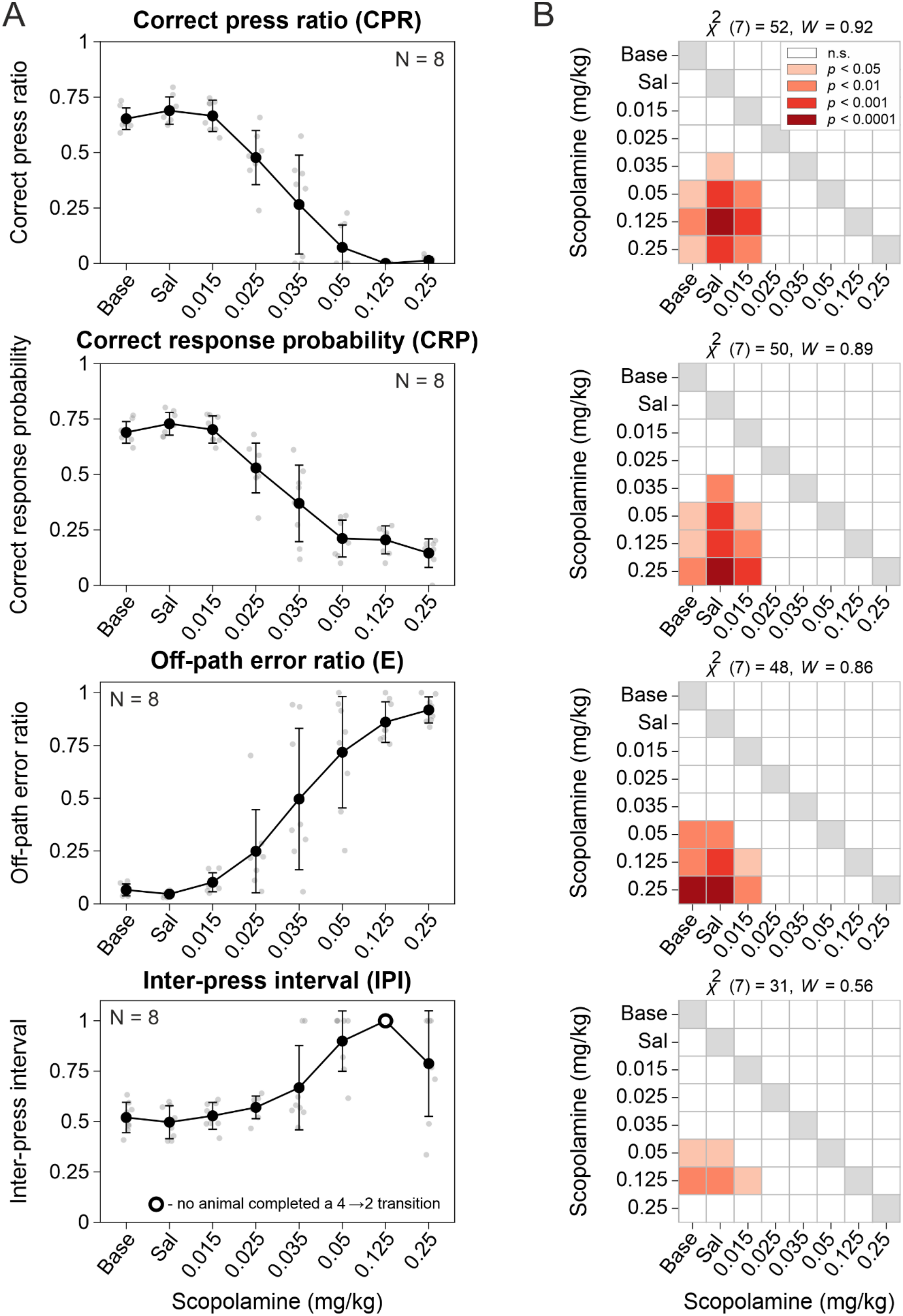
Dose-dependent impairment of sequential spatial memory following scopolamine administration. **(A)** Effects of saline and six scopolamine doses (0.015–0.25 mg/kg) on correct press ratio (CPR), correct-response probability (CRP), off-path error ratio (E), and inter-press interval (IPI) during retrieval of the learned 7→4→2 sequence (n = 8 rats). Baseline (Base) represents performance before drug administration. **(B)** Pairwise comparisons between conditions using Nemenyi post-hoc tests following Friedman tests. Colors indicate significance levels (see legend). Friedman statistics are shown above each matrix.

Nemenyi post-hoc comparisons showed that performance remained largely comparable to baseline and saline at the lowest scopolamine doses, with significant impairments emerging as the dose increased. For CPR and CRP, significant differences were concentrated at doses of 0.05 mg/kg and above, with differences from saline already apparent at 0.035 mg/kg, and the strongest differences observed at 0.125 and 0.25 mg/kg. E showed a similar dose-dependent pattern, with significant differences emerging from 0.05 mg/kg and higher doses producing significantly more off-path spatial errors than baseline, saline, and the lowest-dose conditions. IPI was less strongly affected, with significant differences restricted mainly to comparisons of 0.05–0.125 mg/kg with the lower-dose or control conditions (Fig. 4B). Together, these results demonstrate a dose-dependent deterioration in sequence performance following scopolamine administration, reflected in reduced overall performance and press accuracy, increased spatial errors, and slower execution of the learned 4→2 transition.

The dose-dependent impairment was also apparent in the animals’ spatial behavior (Fig. 5). Overlaid trajectories and corresponding position heatmaps showed an organized spatial pattern during baseline retrieval, with repeated movements along the learned 7→4→2 route and prominent occupancy around the final target button (button 2). With increasing scopolamine dose, trajectories became progressively more dispersed and the characteristic concentration of occupancy around the learned sequence became less apparent, particularly at higher doses. Thus, the spatial tracking data qualitatively illustrated the progressive disruption of organized task behavior observed in the quantitative sequence measures. Notably, changes in the quantitative measures were detectable while recognizable spatial organization was still present in the trajectory and occupancy plots, suggesting that press-based measures can capture aspects of sequential performance that are not readily apparent from gross spatial behavior alone.

**Figure 5.**
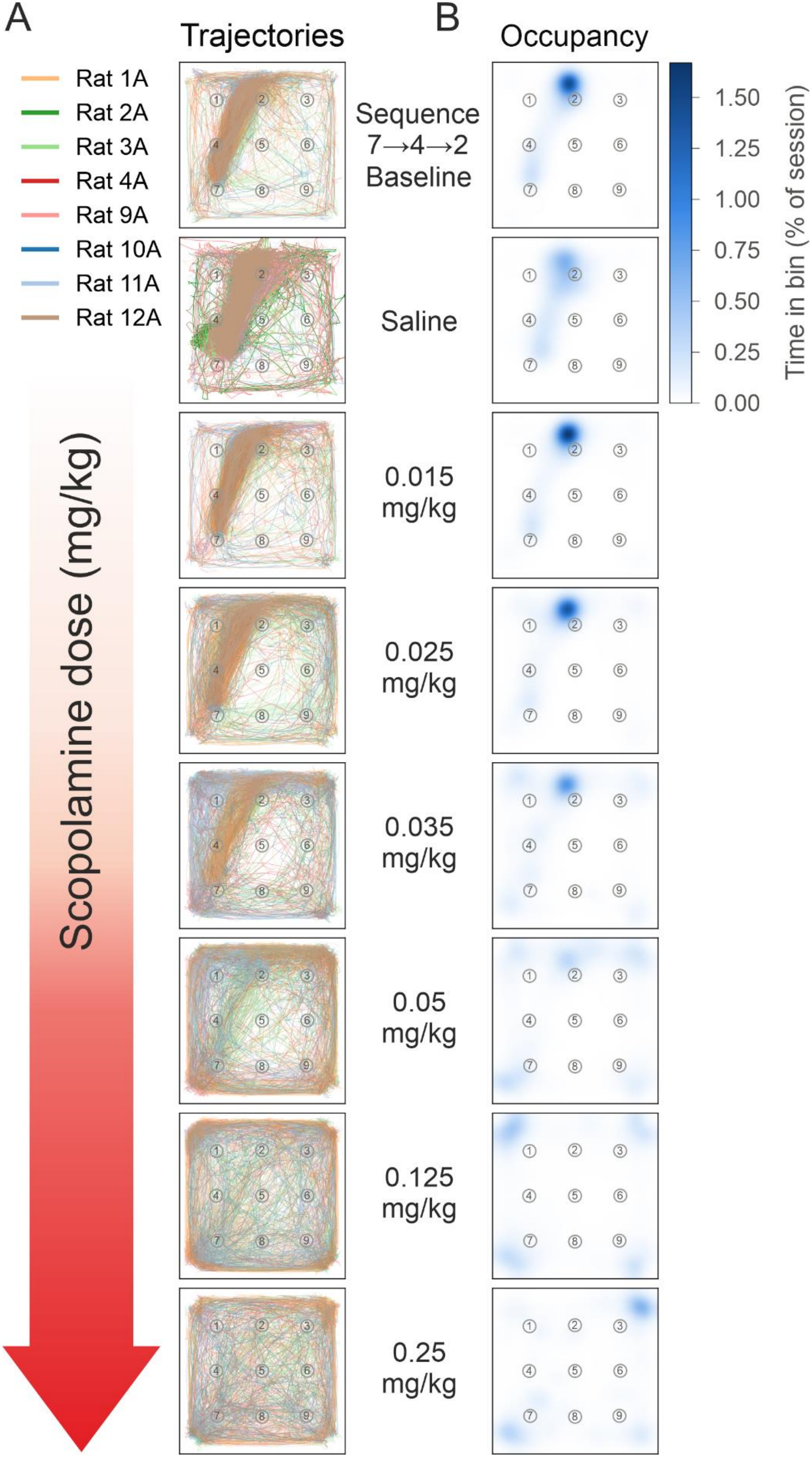
Effects of scopolamine on spatial trajectories and occupancy during sequential memory retrieval. **(A)** Overlaid movement trajectories of eight rats during baseline, saline, and six scopolamine dose conditions (0.015–0.25 mg/kg) while performing the learned 7→4→2 sequence. Different colors represent individual rats. **(B)** Corresponding spatial occupancy heatmaps showing the percentage of session time spent in each spatial bin. Higher scopolamine doses were associated with more dispersed trajectories and reduced occupancy around the learned sequence, particularly the pellet chute and the final button of the target sequence (button 2). Button numbers indicate their positions in the 3 × 3 grid.

### Memory Score (MS)

To integrate the complementary aspects of task performance captured by the four behavioral measures, we derived a spatial Memory Score (MS). MS was calculated as the mean of CPR, CRP, inverted E, and inverted IPI, such that higher values consistently represented better performance across all four components. During acquisition of the 7→4→2 sequence, MS increased progressively across the 18 training sessions (Fig. 6A), with a significant overall effect of training (Friedman test: χ²(17) = 224, W = 0.29, p < 0.0001). Nemenyi post-hoc comparisons showed significant differences predominantly between the first three sessions and subsequent training, while differences among later sessions were less frequent. Thus, MS captured the overall progression of learning in a single measure, integrating the rapid reduction in spatial errors, progressive improvements in overall performance and press accuracy, and the more prolonged improvement in execution latency. The memory score was also sensitive to pharmacological impairment. MS decreased progressively with increasing doses of scopolamine (Fig. 6B), with a strong overall effect across conditions (χ²(7) = 49, W = 0.87, p < 0.0001). By integrating the four behavioral measures, MS provided a single, coherent dose response profile that captured the combined deterioration in overall performance, press accuracy, spatial errors, and execution latency.

**Figure 6.**
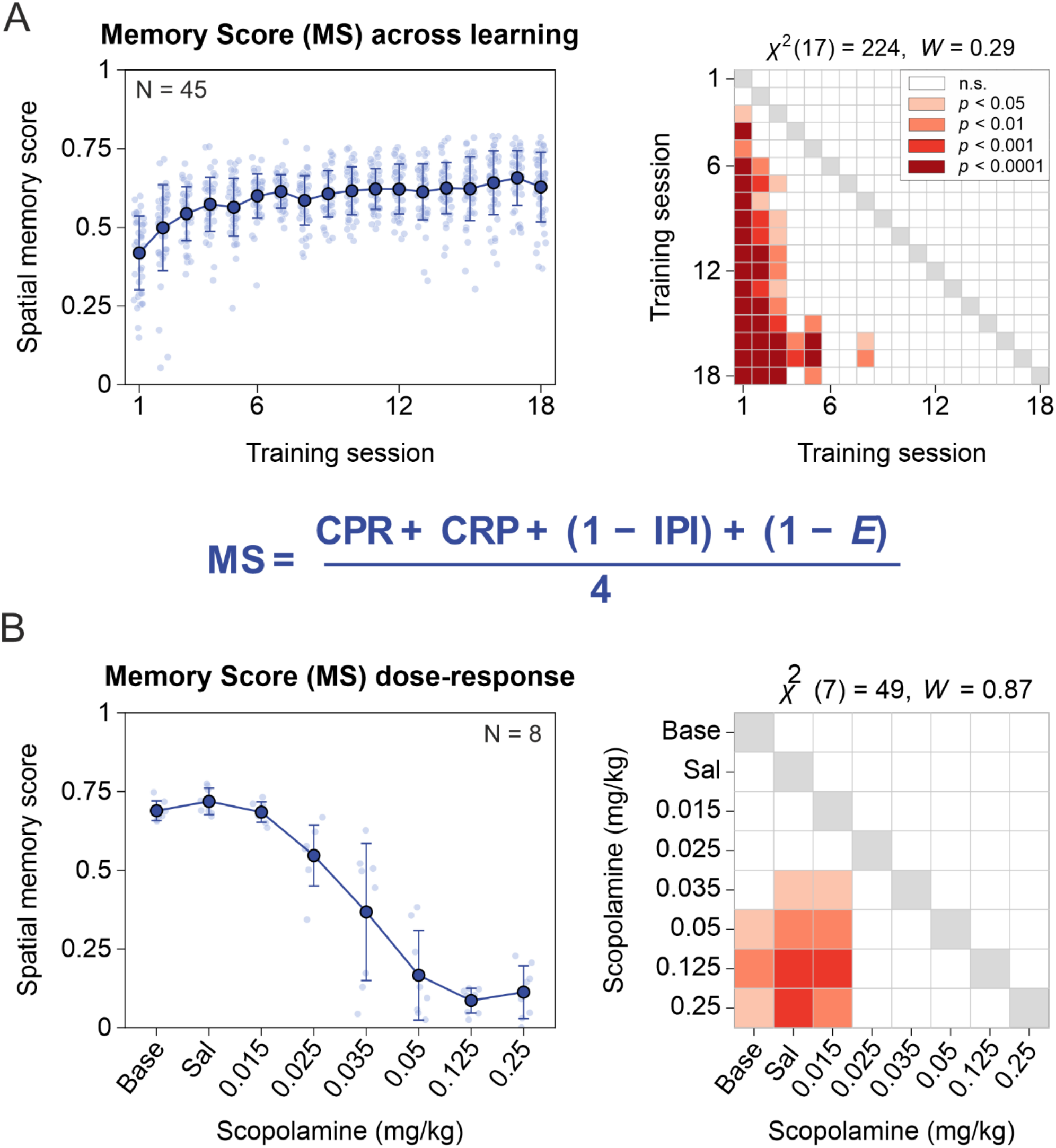
Memory Score (MS) during sequence acquisition and following scopolamine administration. **(A)** Changes in MS across 18 training sessions during acquisition of the 7→4→2 sequence (n = 45 rats). MS was calculated as the mean of CPR, CRP, inverted E, and inverted IPI, as shown in the formula. **(B)** Effects of saline and six scopolamine doses (0.015–0.25 mg/kg) on MS during retrieval of the learned sequence (n = 8 rats). Baseline (Base) represents performance before drug administration. Pairwise comparisons were performed using Nemenyi post-hoc tests following Friedman tests. Colors indicate significance levels (see legend). Friedman statistics are shown above each matrix.

### Behavioral measures across different sequence and reward configurations

To examine how different task demands were reflected in the individual behavioral measures and their combined contribution to the Memory Score, rats were tested across several sequence and reward configurations. This allowed us to determine whether changes in task configuration affected CPR, CRP, E, and IPI similarly, or produced distinct patterns across measures, and how these differences were reflected in the resulting MS.

In rats proficient in 7→4→2, the sequence was extended either by inserting an additional instrumental response in the middle (7→4→5→2) or by adding a response at the end (7→4→2→1). A spatially distinct diagonal sequence, 7→5→3, was acquired through an analogous training progression. These configurations varied both sequence length and spatial arrangement while preserving the general structure of the task.

We further tested whether sequence performance depended on obtaining the reward at a fixed spatial location. Under the random reward condition, pellets were delivered toward the center of the arena and dispersed to variable locations, while the wall-mounted visual reward cue was removed. Thus, successful sequence completion remained associated with food delivery, but the location at which the reward was obtained was no longer spatially fixed. This configuration was tested in a separate cohort of eight rats trained with variable reward locations from the beginning using the 7→4→2 and 7→5→3 sequences, and in eight rats from the main cohort previously trained on 7→4→2 with the standard fixed reward location. Representative trajectories from high-performing sessions illustrate successful sequence performance across the different sequence configurations and reward conditions (Supplementary Fig. S5). Corresponding videos are available in the project repository.

Across the first eight sessions, the different task configurations produced distinct profiles of behavioral performance. Differences between conditions were assessed using linear mixed-effects models fitted to ranked data, with rat identity included as a random intercept, followed by pairwise contrasts with Holm correction. Changes relative to the first session within each condition were assessed using linear mixed-effects models fitted to ranked data, with rat identity included as a random intercept and Holm-corrected contrasts (Fig. 7A-C). This was particularly apparent when comparing the standard 7→4→2 sequence (n = 45) with the extended 7→4→5→2 sequence (n = 28), which required learning two new transitions (4→5 and 5→2).

**Figure 7.**
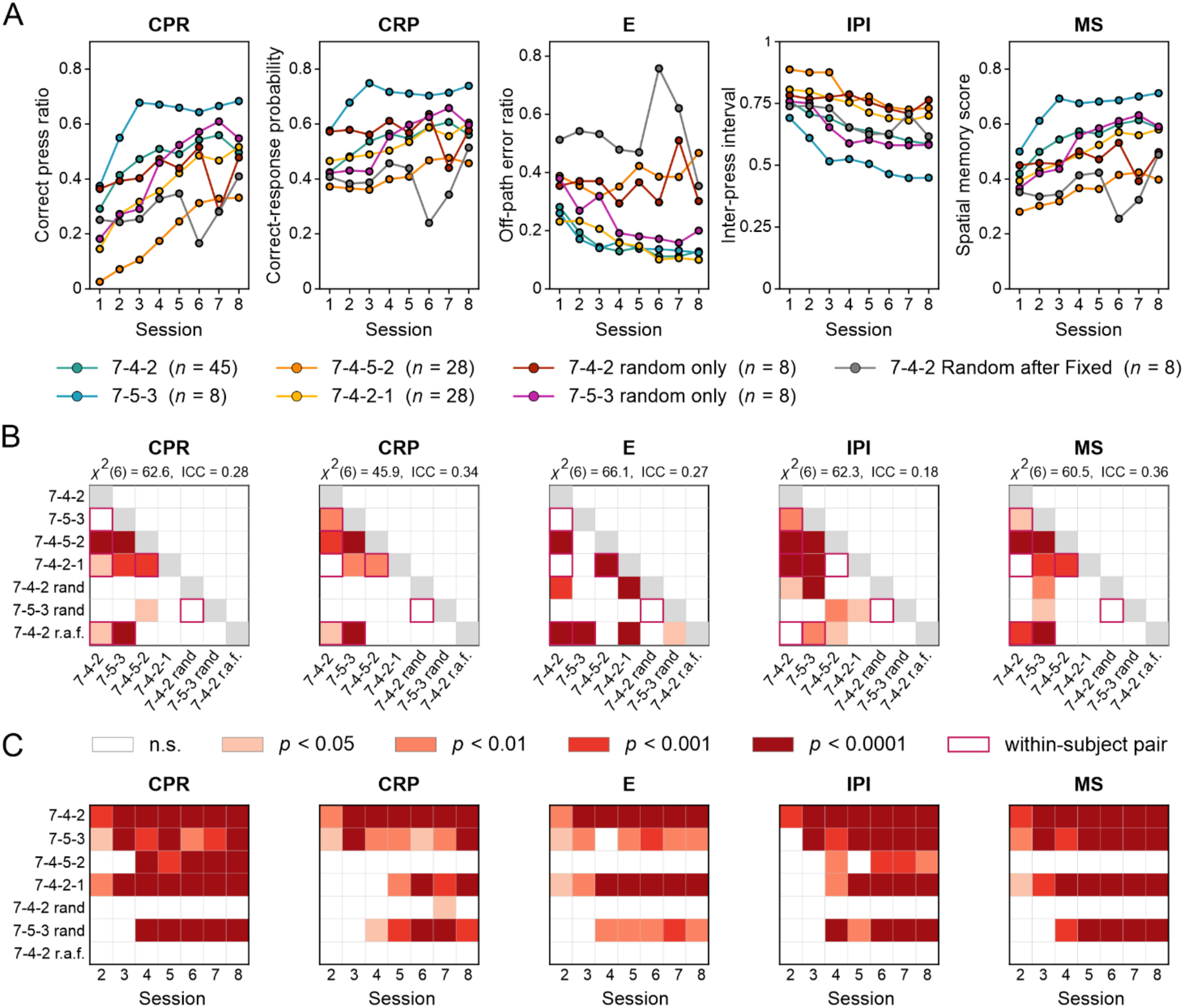
Behavioral performance across different sequence and reward configurations. **(A)** Changes in correct press ratio (CPR), correct-response probability (CRP), off-path error ratio (E), inter-press interval (IPI), and Memory Score (MS) across the first eight sessions of seven task conditions, including three- and four-button sequences with fixed or random reward delivery (n = 8–45 rats per condition). Points are condition means across animals. **(B)** Pairwise comparisons between conditions using linear mixed-effects models fitted to ranked data, with rat identity as a random intercept and Holm-corrected pairwise contrasts. Model χ² statistics and intraclass correlation coefficients (ICC) are shown above each matrix. Pink outlines indicate comparisons involving repeated measurements from the same rats. **(C)** Within-condition comparisons of sessions 2–8 against session 1 using linear mixed-effects models fitted to ranked data, with rat identity as a random intercept and Holm-corrected contrasts. Colors indicate significance levels (see legend).

While CPR increased progressively in both conditions, it remained substantially lower in the extended sequence throughout training. In rats performing 7→4→2, CPR and CRP followed similar patterns, with both measures increasing rapidly during the first sessions. In contrast, CPR and CRP showed distinct patterns in 7→4→5→2: CPR increased steeply and consistently across sessions, whereas CRP remained relatively stable, with only a modest increase during sessions 6–8 that did not reach statistical significance relative to session 1 (Fig. 7A-C).

Spatial errors (E) showed an even clearer contrast between the two conditions. In 7→4→2, E decreased rapidly during the first three sessions before stabilizing at a lower level. In 7→4→5→2, however, the initial decrease was less pronounced, with no significant differences from session 1. After the first three sessions, E began to fluctuate and eventually rose above its starting level in the final session. In contrast, IPI showed similar patterns in both sequences, decreasing progressively across sessions, but remained consistently higher in 7→4→5→2 than in 7→4→2. For these sequences, IPI represented the final transition, 4→2 and 5→2, respectively (Fig. 7A-C).

Ultimately, these differences were reflected in MS, which integrates all four behavioral measures. Although MS showed an overall increasing trend in both sequences, its values remained consistently lower in 7→4→5→2 than in 7→4→2. Moreover, the improvement relative to the first session was significant only in 7→4→2, while no significant changes relative to session 1 were observed in 7→4→5→2 (Fig. 7A-C).

A different pattern emerged when comparing the standard 7→4→2 sequence (n = 45) with the diagonal 7→5→3 sequence (n = 8), which preserved the three-button sequence length but changed its spatial arrangement. CPR increased more rapidly in 7→5→3, reaching approximately 0.68 by the third session and remaining relatively stable thereafter, while in 7→4→2 it increased more gradually across sessions, although differences between the two conditions were not statistically significant. CRP showed a similar pattern, but with significantly higher values in 7→5→3. In contrast, spatial errors (E) showed almost identical patterns and values in both sequences, decreasing rapidly during the first sessions before stabilizing at comparable levels. IPI also decreased in both conditions, but the reduction was considerably greater in 7→5→3, with significantly lower values than in 7→4→2. Ultimately, these differences were reflected in MS, which increased rapidly during the first three sessions of 7→5→3 and remained consistently higher than in 7→4→2, although the difference was not statistically significant (Fig. 7A-C). The faster improvement in 7→5→3 may partly reflect the rats’ previous experience with 7→4→2, which they had already mastered before learning the diagonal sequence.

The 7→4→2 random-reward condition showed considerable fluctuations across sessions, particularly in CPR and E. In session 7, a marked reduction in CPR coincided with an increase in E, while CRP and IPI changed less, resulting in a smaller reduction in MS. Rats previously trained with fixed reward delivery showed a different, generally less stable performance profile when tested with random rewards (Fig. 7A).

### Behavioral measures under altered sensory and motivational conditions

To examine the role of auditory feedback and food motivation in task performance without altering the learned sequence contingency, two additional behavioral controls were performed. In the no-sound condition, all auditory feedback was disabled while rats retrieved an already learned sequence, allowing us to assess the importance of auditory cues for sequence execution in proficient animals. In the no-food-restriction condition, rats had ad libitum access to food in their home cages before testing, allowing us to examine whether proficient animals would continue performing instrumental responses to obtain palatable rewards despite the absence of food restriction. These manipulations also allowed us to assess how changes in sensory feedback and motivational state affected CPR, CRP, E, IPI, and the resulting Memory Score.

To assess the effects of removing auditory feedback, performance during three consecutive sessions of the learned 7→4→2 sequence without sound was compared with the three preceding retrieval sessions under standard conditions (n = 37 rats). Linear mixed-effects models fitted to ranked data, with rat identity as a random intercept, were used to assess differences across sessions, followed by Holm-corrected pairwise comparisons (Fig. 8A). Removal of auditory feedback produced modest reductions in CPR and CRP, with significant differences observed between control sessions and preceding baseline sessions. These changes were also reflected in MS, particularly during the third no-sound session. In contrast, E and IPI remained relatively stable, with no significant differences between baseline and no-sound sessions. These results suggest that auditory feedback contributes to performance of the learned sequence, although proficient rats were able to execute it without sound.

**Figure 8.**
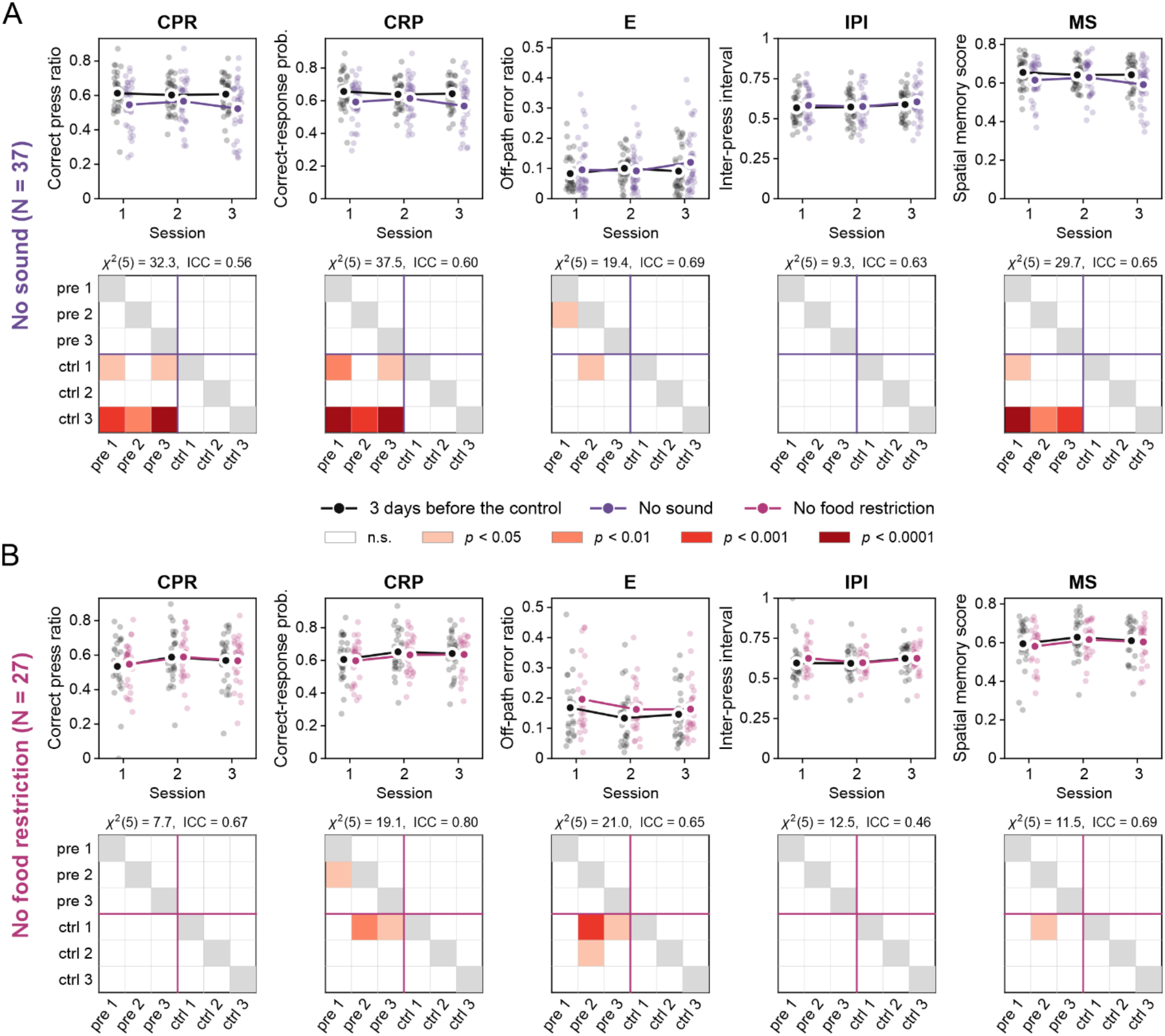
Behavioral performance under altered sensory and motivational conditions. **(A)** Effects of removing auditory feedback (n = 37 rats) and **(B)** food restriction (n = 27 rats) on correct press ratio (CPR), correct-response probability (CRP), off-path error ratio (E), inter-press interval (IPI), and Memory Score (MS) during retrieval of the learned 7→4→2 sequence. Performance across three control sessions was compared with the three preceding sessions under standard conditions. Black and colored lines represent group means, with individual rat values shown as points. Differences were assessed using linear mixed-effects models fitted to ranked data, with rat identity as a random intercept, followed by Holm-corrected pairwise comparisons. Model χ² statistics and intraclass correlation coefficients (ICC) are shown above each matrix. Colors indicate significance levels (see legend).

To assess the effects of removing food restriction, performance during three consecutive sessions of the learned 7→4→2 sequence following ad libitum food access was compared with the three preceding retrieval sessions under standard food restriction (n = 27 rats). Overall performance remained largely unchanged, with no significant differences in CPR or IPI between sessions. CRP and E showed small changes, with significant differences in selected pairwise comparisons, but without a consistent deterioration in performance. Similarly, MS remained relatively stable, with only one significant comparison between a preceding session and the no-food-restriction condition (Fig. 8B). These results demonstrate that proficient rats continued to perform the learned sequence and obtain palatable rewards even without food restriction, with relatively minor changes in the individual behavioral measures and overall MS.

### Analytical relationships and empirical evaluation of Memory Score components

We first examined how the measures correlated within animals, comparing consecutive sessions across all task conditions (Fig. 9A). Changes in CPR and CRP were strongly associated (slope = +0.72, R² = 0.82), changes in CRP and E showed a moderate inverse relationship (slope = −0.86, R² = 0.52), and a weaker inverse relationship was observed between CPR and E (slope = −0.60, R² = 0.39). All pairings involving IPI were weak (R² = 0.08–0.12). Sequence completion, press accuracy and spatial errors therefore tended to move together, whereas execution latency varied largely independently of them.

**Figure 9.**
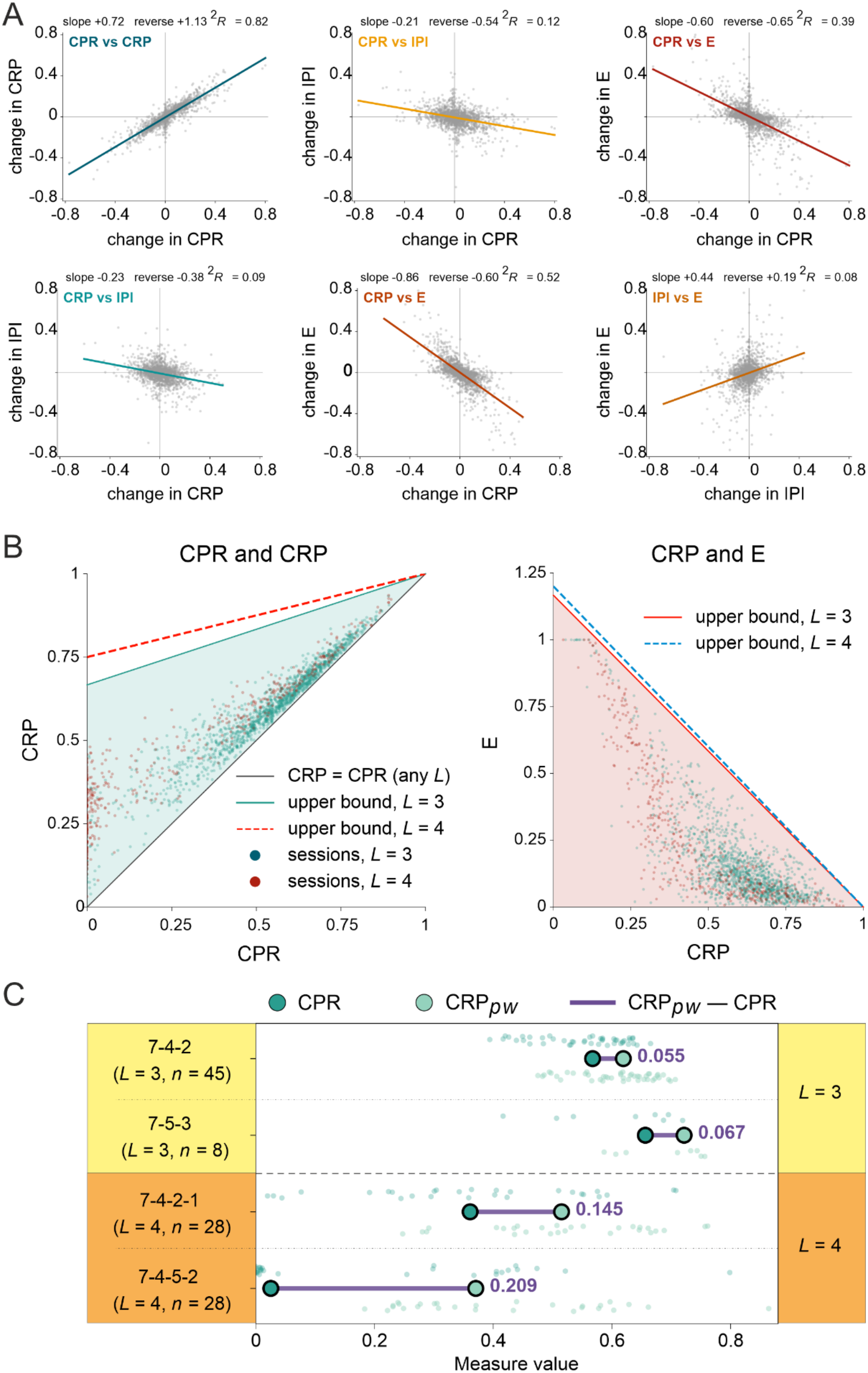
Analytical relationships between the Memory Score components. **(A)** Pairwise relationships between session-to-session changes in the four component measures. Each point is one pair of consecutive sessions from the same animal within the same task condition; axes show the change in each measure between the two sessions. Coloured lines are ordinary least-squares fits of the measure on the ordinate against the measure on the abscissa; above each panel, slope is that fit, reverse is the fit with the variables exchanged, and R² is the shared variance. **(B)** Analytical bounds relating the measures, with one point per session. Left: CRP cannot fall below CPR (solid grey line) and cannot exceed CPR + (1 − CPR)(L − 1)/L, the upper bound shown separately for three- and four-button sequences. Right: E cannot exceed (1 − CRP)(10 − L)/(9 − L). Shaded areas are the permitted regions. (C) Median CPR and CRP for each target sequence, with the bar between them giving the difference CRP − CPR (value printed at the right of each bar). Small semi-transparent points are individual animals, one per measure per animal, jittered above (CPR) and below (CRP) each row; filled markers are medians across animals. Rows are grouped by target sequence length, three-button above and four-button below the dashed divider. n denotes the number of animals contributing to each condition.

To establish which behavioral changes each measure can detect, we evaluated the measures analytically on a baseline session defined by the mean event counts of the all cohorts and varied one count at a time (Table 1). Reducing the number of completed sequences lowered CPR and CRP and raised E together (ΔCPR = −0.218, ΔCRP = −0.191, ΔE = +0.116). In contrast, redistributing the same number of errors so that all fell outside the target sequence changed E substantially (ΔE = +0.336) while leaving CPR and CRP exactly unchanged, because neither measure contains the off-path count. Likewise, doubling the latency of the final transition changed only IPI (ΔIPI = +0.153). Each measure therefore detects a behavioral change to which at least one of the others is formally blind, which is why E and IPI are retained: spatial selection of the response is observable only through E, execution speed only through IPI.

**Table 1.**
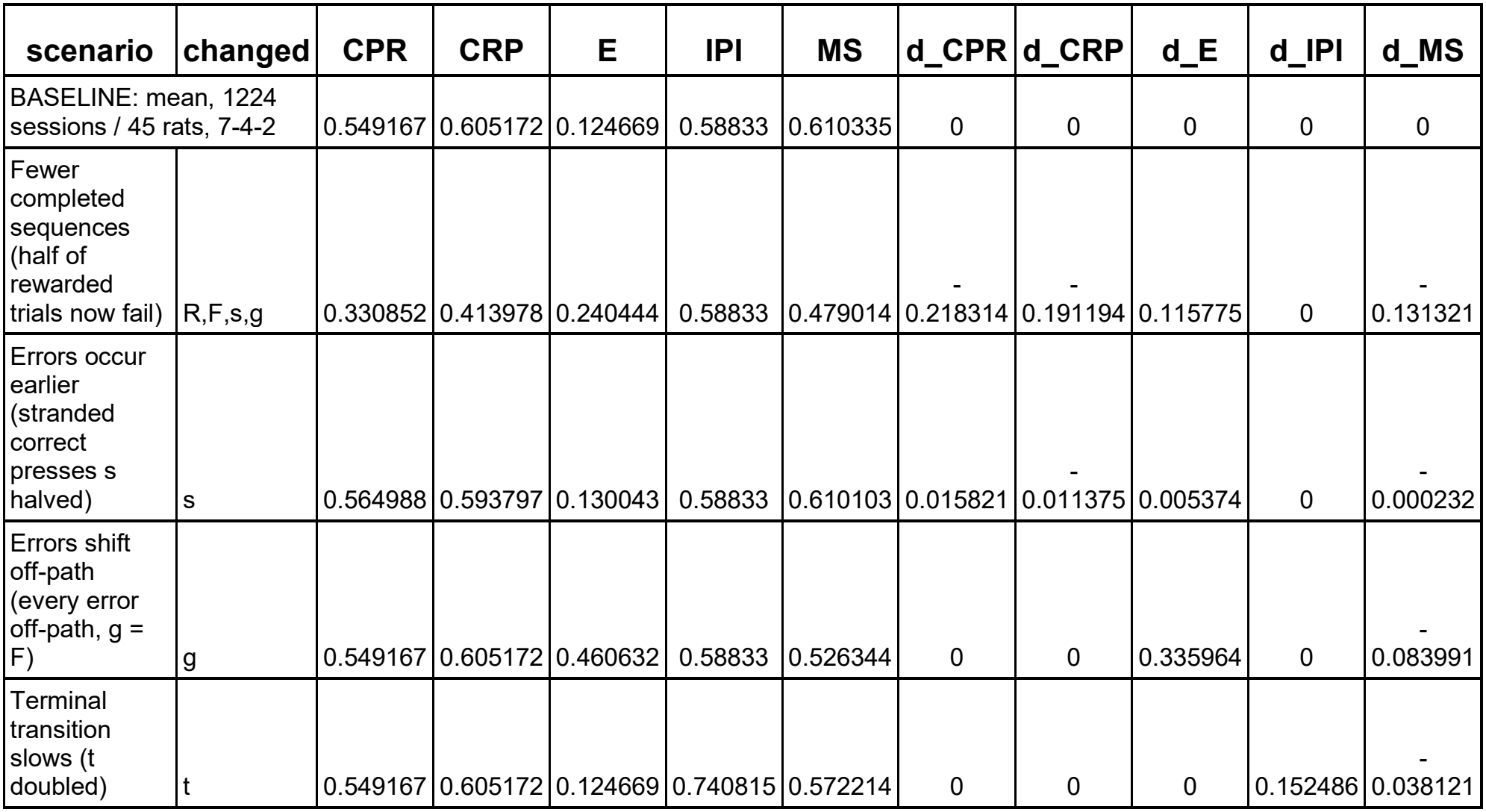
Sensitivity of the component measures to isolated changes in behavioral event counts. The four measures were evaluated analytically on a reference session defined by the mean all cohorts event counts. In each scenario one or more of these counts was altered as indicated in the changed column and the measures recomputed from their definitions; no fitted or free parameters are involved. Rows give the resulting values of CPR, CRP, E, IPI and MS, and the columns prefixed *d_* give the change in each measure relative to the baseline row. All values are dimensionless indices on the interval [0, 1]; higher values indicate better performance for CPR, CRP and MS, and worse performance for E and IPI, which enter MS inverted.

| **scenario** | **changed** | **CPR** | **CRP** | **E** | **IPI** | **MS** | **d_CPR** | **d_CRP** | **d_E** | **d_IPI** | **d_MS** |
|---|---|---|---|---|---|---|---|---|---|---|---|
| BASELINE: mean, 1224 sessions / 45 rats, 7-4-2 |  | 0.549167 | 0.605172 | 0.124669 | 0.58833 | 0.610335 | 0 | 0 | 0 | 0 | 0 |
| Fewer completed sequences (half of rewarded trials now fail) | R,F,s,g | 0.330852 | 0.413978 | 0.240444 | 0.58833 | 0.479014 | -0.218314 | -0.191194 | 0.115775 | 0 | -0.131321 |
| Errors occur earlier (stranded correct presses s halved) | s | 0.564988 | 0.593797 | 0.130043 | 0.58833 | 0.610103 | 0.015821 | -0.011375 | 0.005374 | 0 | -0.000232 |
| Errors shift off-path (every error off-path, g = F) | g | 0.549167 | 0.605172 | 0.460632 | 0.58833 | 0.526344 | 0 | 0 | 0.335964 | 0 | -0.083991 |
| Terminal transition slows (t doubled) | t | 0.549167 | 0.605172 | 0.124669 | 0.740815 | 0.572214 | 0 | 0 | 0 | 0.152486 | -0.038121 |

We examined the constraints that relate the measures (Fig. 9B). By definition CRP cannot be lower than CPR, because it includes correct responses from unsuccessful as well as rewarded trials, and the maximum possible difference between them depends on sequence length, with a larger difference permitted for four-button than for three-button sequences. E is in turn bounded by CRP, because an increase in the proportion of correct responses limits the proportion of presses that can fall outside the target sequence. Observed session values occupied the interior of these permitted regions rather than lying along their boundaries, confirming that the measures are formally related but not redundant.

The dissociation between CPR and CRP was most pronounced across target sequences (Fig. 9C). The median difference CRP − CPR was 0.055 for 7→4→2 and 0.067 for 7→5→3, but 0.145 for 7→4→2→1 and 0.209 for 7→4→5→2; pooled by length, the gap was larger for four- than for three-button sequences, with a four-button animal showing the larger gap in most of the cross-group pairs. In 7→4→5→2 the separation was extreme: animals completed almost no sequences (CPR = 0.025) while more than a third of their presses were correct at their stage (CRP = 0.371). Such partial execution, entering the sequence and stalling before completion, is identifiable only when completion and press accuracy are reported together, and would be read as near-total failure by CPR alone or as moderate competence by CRP alone. Both measures are therefore required.

## Discussion

In this study, we introduce an automated behavioral paradigm for investigating sequential spatial memory through instrumental responses at multiple spatial locations in freely moving rats (Switchboard Test). We demonstrated its applicability across 53 rats trained to perform sequences of different lengths and spatial configurations, under varying sensory and motivational conditions. This appetitive task allows animals to initiate sequences voluntarily and perform them at their own pace, without punishment for incorrect responses. To quantify performance, we developed four complementary behavioral measures and a combined Memory Score. To further validate the task, we administered scopolamine, a muscarinic receptor antagonist known to impair spatial memory, which produced dose-dependent impairments in learned sequence performance, demonstrating the sensitivity of our task to pharmacologically induced impairment of spatial memory. The apparatus combines configurable training protocols, automated control through a graphical user interface, and interchangeable components that facilitate experimental manipulations and control recordings. Dedicated software supports data acquisition, processing, and analysis. The apparatus was also designed to accommodate extracellular electrophysiological recordings, particularly from spatially tuned neurons such as place cells, and deep brain stimulation, with attention to reducing potential sources of mechanical and electrical interference. Together, these features provide a practical and versatile framework for investigating the behavioral and neural mechanisms underlying sequential spatial memory.

Traditional spatial memory paradigms, including the Morris water maze, Barnes maze, radial arm maze, and hole board test, have provided important tools for investigating spatial learning and memory in rodents (Dubreuil et al., 2003; Van Der Staay et al., 2012; Vorhees and Williams, 2014; Gawel et al., 2019). However, many of these tasks offer a limited number of trials per session or lack discrete behavioral responses that can be precisely aligned with neuronal activity (Morales et al., 2020). Automated behavioral environments have addressed some of these limitations by incorporating spatially distributed response locations, programmable task contingencies, and precise behavioral measurements (Post et al., 2011; Kundey and Fountain, 2014; Morales et al., 2020; Jankowski et al., 2023). Our apparatus builds on these approaches by combining continuous, freely moving behavior with the requirement to perform a learned sequence of instrumental responses at multiple spatial locations.

Three design choices were particularly important in developing the Switchboard Test: (I) requiring a learned sequence of spatial responses rather than navigation to a single goal, (II) using instrumental responses at defined locations separated from rewards rather than passive position detection, and (III) allowing freely organized movement within an open field environment.

### (I) Sequential spatial responses

Many established spatial-memory paradigms focus on locating a remembered goal, such as the hidden platform in the Morris water maze, or identifying rewarded locations, as in conventional radial-arm maze and cognitive hole-board tasks. However, spatial memory paradigms have also been adapted to investigate learned sequences of spatial choices. For example, Chiba et al. (1997) investigated memory for the order of spatial locations in a dry eight-arm radial maze, while Lee et al. (2023) demonstrated that rats can learn and perform a prescribed sequence of locations in an eight-arm radial water maze. Sequential learning has also been investigated using instrumental responses. Kundey and Fountain (2014) demonstrated that rats can learn structured sequences of lever presses at different locations, even when a consistent motor response pattern is prevented by interleaved random responses. More recently, El-Gaby et al. (2024) trained mice to perform sequences of nose-poke responses at rewarded locations in a 3×3 grid maze and demonstrated that they could generalize the underlying task structure across different spatial configurations. These studies show that rodents can learn not only which locations are relevant, but also the order in which responses must be performed, and can use learned sequence structure when task conditions change. Whereas El-Gaby et al. (2024) focused on how animals learn and generalize abstract sequence structures across different spatial configurations, the Switchboard Test allows freely organized movement between response locations, with reward delivered only after completion of the entire sequence. Extending these findings, Karayanni et al. (2026) demonstrated that rats can rapidly adapt to changing task contingencies during instrumental sequence learning, flexibly adjusting their responses to the current task requirements. Our apparatus also permits animals to be trained on multiple sequences and the target sequence to be changed within a session, providing opportunities to investigate behavioral flexibility and adaptation to changing task contingencies, as demonstrated in a related instrumental sequence learning paradigm by Karayanni et al. (2026). Together, these features allow the accuracy and timing of individual instrumental responses to be examined across different sequence lengths and spatial configurations, while permitting sequence requirements to be changed at any point within a session to investigate learning and behavioral adaptation to changing task contingencies.

### (II) Instrumental responses at defined locations, separated from reward delivery

An important feature of the design is that reaching a location, executing an instrumental response, and obtaining a reward are distinct behavioral events. Each switch press provides a precisely timed measure of the animal’s response at a particular location and stage of the sequence, allowing the accuracy, order, and timing of individual actions to be quantified. Unlike conventional hole board tasks, in which food is placed at specific locations, the switches do not contain rewards, reducing the influence of local food cues (Van Der Staay et al., 2012). Moreover, reward is delivered only after successful completion of the entire sequence, rather than following each correct response. This differs from the sequential spatial task developed by El-Gaby et al. (2024), in which mice received a water reward at each successive goal location. In the Switchboard Test, intermediate responses must therefore be performed without immediate food reinforcement, requiring animals to execute the learned sequence before obtaining a reward. This arrangement allows the contribution of individual responses to sequence performance to be assessed separately from the reinforcing outcome. Similar arrangements have been used to study instrumental sequence learning in rats, including sequences of five nose-poke responses (Turner et al., 2022) and three lever presses (Fraser et al., 2024), with reward delivered only after sequence completion. Other automated instrumental paradigms have been developed to investigate action discovery, selection, and switching under different reinforcement conditions (Fisher et al., 2014), as well as visual discrimination and adaptive response strategies in freely moving mice (Treviño et al., 2018). The Switchboard Test extends this approach to a freely accessible two-dimensional array, allowing spatially organized responses to be examined across different sequence configurations. Such separation of instrumental responses from reward delivery also provides opportunities to investigate neural activity associated with individual actions, sequence progression, and reward anticipation. Related approaches using spatially distributed response ports have demonstrated the value of discrete behavioral events for repeated spatial-memory testing and precise temporal alignment with neuronal activity (Morales et al., 2020). Studies of food-caching birds have further shown that hippocampal activity can distinguish meaningful interactions at a location from spatial occupancy alone (Chettih et al., 2024), providing additional motivation for examining neural activity around instrumental responses. Together, these features provide a framework for examining the behavioral and neuronal correlates of individual instrumental responses and their organization into learned spatial sequences, independently of immediate reward delivery.

### (III) Freely organized movement in an open-field environment

The open-field arrangement allows rats to move freely between all nine response locations, without imposed routes or physical barriers restricting their trajectories. Animals can initiate and perform sequences at their own pace, without punishment for incorrect responses. Unlike the maze developed by El-Gaby et al. (2024), in which movement between goal locations is constrained by connecting pathways, the Switchboard Test provides unrestricted access to all nine response locations. This allows sequences to include both adjacent and distant switches without requiring animals to pass through intermediate locations. Importantly, the same sequence of instrumental responses can be completed using different trajectories, allowing the organization of spatial movement to be examined independently of the prescribed response order. Animals can therefore develop preferred routes and movement strategies, which can be analyzed alongside sequence accuracy and response timing. The interchangeable floor and wall also allow structured sequence performance and free exploration or foraging to be examined within the same physical environment. These different behavioral conditions provide an opportunity to investigate how hippocampal place-cell activity relates to the spatial organization of behavior. During learned sequence performance, animals develop preferred trajectories between response locations, whereas free exploration or foraging may produce more distributed spatial coverage.

Morales et al. (2020) addressed the problem of stereotyped trajectories by introducing randomized task conditions to improve spatial sampling during memory testing. In contrast, the Switchboard Test allows such trajectories to develop naturally, making it possible to examine how learned patterns of movement and instrumental responses relate to hippocampal spatial representations. Automated environments designed for freely moving rats have demonstrated the feasibility of combining precise behavioral control with extracellular electrophysiology (Jankowski et al., 2023). Subsequent studies have also shown that neuronal activity can reflect task engagement and task-related events, including changes in sensory representations (Polterovich et al., 2018) and task alignment (Niediek et al., 2024). Together, these findings support the investigation of neuronal activity during learned sequence performance and free exploration, although differences in trajectories, spatial occupancy, and movement must be considered when interpreting changes in neuronal activity.

### Spatial arrangement of reward delivery and sequence learning

In the standard configuration of our paradigm, the 7→4→2 sequence progresses toward the reward dispenser. This arrangement was intended to facilitate learning by directing the animals toward the reward location as they progressed through the sequence. Previous studies have shown that spatial proximity and movement direction relative to a food source can influence conditioned behavior. For example, pigeons responded more strongly to stimuli moving toward a food hopper than to stimuli moving away from it (Cabrera et al., 2009). Both rats and pigeons have also been shown to prefer manipulanda located closer to a food source, while rats adjust their response patterns according to the distance between the manipulandum and reward location (Reilly et al., 2012). Similarly, Ribes-Iñesta et al. (2020) found that rats obtained fewer rewards when water was delivered at a location distant from the lever, compared with a proximal response–reward arrangement. In a subsequent study, Ribes-Iñesta et al. (2020) demonstrated that the spatial arrangement of response locations relative to a food dispenser influences instrumental behavior in rats. When three levers were positioned near the dispenser, rats concentrated their activity in that area, whereas distributing the levers across different walls resulted in more extensive movement and altered response patterns.

The importance of spatial response organization is also illustrated by our earlier work. In a multiple-strategy task (strategies A, B, and C), rats initially preferred the simpler strategy of moving between neighboring reward locations (A) over an alternative offering three times greater reward (B). The latter required rats to move approximately 20 cm away from the response port, wait for an auditory cue, and then return to the port. Rats adopted strategy B only after strategy A was programmatically disabled. Interestingly, once learned, strategy B continued to be used even after strategy A became available again, with animals frequently alternating between the two strategies (Jankowski et al., 2023).

Together, these findings indicate that the spatial relationship between instrumental responses and reward delivery can influence response selection, movement patterns, and the efficiency of reward acquisition. In the present study, we further examined the role of reward location in two geometrically distinct sequences (7→4→2 and 7→5→3) by comparing the standard configuration with a condition in which pellets were delivered through a tube positioned above the center of the arena and dispersed to variable locations (Supplementary Fig. S4). We tested both rats trained under this condition from the outset and rats previously trained with reward delivery at a fixed location on the apparatus wall (7→4→2). Overall, performance tended to be more consistent under the fixed-reward arrangement, with some statistically significant differences across different measures and conditions.

### Comparison of scopolamine sensitivity across spatial memory tasks

Systemic administration of scopolamine, a muscarinic acetylcholine receptor antagonist, is widely regarded as a gold-standard pharmacological model for inducing memory impairment in preclinical research (Jagielska et al., 2025). By disrupting cholinergic signaling, scopolamine interferes with processes involved in spatial learning and memory. This can impair the acquisition and retention of spatial information, disrupt the formation and stability of spatial representations, and reduce the ability to use previously learned spatial relationships to navigate toward a goal. At the behavioral level, these effects are reflected in slower learning, increased navigation errors, and reduced accuracy in locating previously learned goal positions (Svoboda et al., 2017). At the neuronal level, scopolamine has been shown to reduce the spatial specificity of hippocampal place cells and disrupt the spatial tuning of entorhinal grid cells, providing a potential neural basis for the observed deficits in spatial navigation and memory (Newman et al., 2014; Svoboda et al., 2017).

The performance of rats in our sequential spatial memory task (7→4→2) was impaired by scopolamine in a dose-dependent manner, with the strongest effects observed in the correct press ratio (CPR), correct-response probability (CRP), and off-path error ratio (E), resulting in a significant decrease in the memory score (MS). Significant effects were observed at doses as low as 0.035 mg/kg, with the greatest interindividual variability at this dose. At 0.05 mg/kg, impairment became more consistent across animals (Figs. 4 and 5B). Previous studies have demonstrated scopolamine-induced spatial memory deficits in rats across a wide range of doses, depending on the behavioral task and experimental conditions. In the Morris water maze, impaired spatial learning has been reported at doses of 0.1–0.2 mg/kg (Burešová et al., 1986), while other studies have used 0.4–1.0 mg/kg to produce substantial deficits (Okaichi and Okaichi, 2000; Janas et al., 2005; Jalkanen et al., 2007). Similarly, radial-maze studies have reported impaired working and reference memory at 0.25–0.8 mg/kg, with lower doses sometimes producing no detectable effects (Beatty and Bierley, 1985; Okaichi et al., 1989). In an object-location recognition task, Pitsikas (2009) observed impairment at 0.2 mg/kg but not at 0.07 mg/kg. However, some spatial tasks have shown considerably greater sensitivity. Peele and Baron (1988) reported disrupted accuracy and increased errors in an automated radial-arm maze following scopolamine administration at doses beginning at 0.03 mg/kg, while another study using a 12-arm radial maze also found impairment at 0.03 mg/kg. Newman and Gold (2016) reported significant impairment of spontaneous alternation at 0.05 mg/kg. These findings show that sensitivity to scopolamine varies substantially across spatial memory paradigms. The significant impairment observed in our task at 0.035–0.05 mg/kg is within the lower range of scopolamine doses reported to impair spatial memory in rats. This sensitivity is comparable to that reported in some radial-maze and spontaneous-alternation tasks, while substantially higher doses are commonly required to produce impairment in the Morris water maze and object-location recognition tasks.

These data suggest that our task is a highly sensitive tool for assessing spatial memory through sequences of instrumental actions in rats. Moreover, by combining several complementary measures of sequence performance (CPR, CRP, E, IPI, and MS), our task can be used to evaluate the effects of pharmacological agents on sequential spatial memory, including changes in response accuracy, error patterns, and response timing.

### Sequence performance without food restriction

An interesting observation was that rats continued performing the learned target (7→4→2) sequence even without food restriction. Given the prolonged training required to acquire the task, this suggests that a relatively demanding sequence of instrumental responses may become easier to execute with practice, while remaining sufficiently rewarding to sustain performance in the absence of food restriction. Previous studies have shown that rats will work to obtain preferred food rewards even when standard laboratory chow is freely available (Cousins et al., 1993; Cousins and Salamone, 1994). The role of effort in reward-motivated instrumental behavior in rats has also been investigated using tasks with adjustable response demands (Porter and Hillman, 2019). Similarly, Kohler et al. (2022) demonstrated that mice can perform an automated spatial memory task for palatable food rewards without food deprivation. Studies using the IntelliCage system have further demonstrated that complex cognitive tasks can be supported by alternative motivational protocols without restricting access to water, although more demanding tasks may require additional incentives to maintain performance (Ma et al., 2023). Prolonged training is also required in other operant spatial memory paradigms, such as the delayed-matching-to-position task developed by Teutsch and Kätzel (2019), in which mice required approximately three months of training to reach criterion performance. Extensive training may also promote more automatic or habitual patterns of responding, although efficient sequence execution does not necessarily imply habitual responding (Dezfouli and Balleine, 2012; Dezfouli et al., 2014). Continued engagement may additionally reflect intrinsic motivation, as animal behavior can be influenced by both extrinsic rewards and intrinsic incentives associated with the activity itself (Karayanni and Nelken, 2022). Thus, continued sequence execution under non-food-restricted conditions may reflect reduced execution demands, the persistent incentive value of food rewards, and the possible contribution of learned automatic responses and intrinsic motivation.

In conclusion, our study provides a flexible and automated approach to studying how rats learn and remember sequences of spatially organized actions. By combining freely organized movement with precisely timed instrumental responses, the task allows different aspects of learning and memory to be measured, including sequence completion, response accuracy, spatial errors, and execution timing. We demonstrated its applicability across different sequence configurations and its sensitivity to pharmacologically induced impairment at relatively low doses of scopolamine. Together with its compatibility with electrophysiological recordings and brain stimulation, these features make the Switchboard Test a practical tool for investigating how sequential spatial memories are acquired, expressed, and represented in the brain.

## Author contributions

RS: Methodology, hardware, 3D design, software, data curation, analytical conceptualization, data analysis, writing – original draft; KM: Animal training, investigation, data collection, 3D arena renders; DT: Analytical conceptualization, data analysis, visualization, writing – original draft; WŻ: Investigation, ethics documentation, writing – review & editing; KD: Investigation, data collection; OP: Investigation, data collection; PK-G: Pharmacological resources; DW: 3D printing, technical support; JK: Acoustic calibration; JN: Analytical methodology, scientific consultation, writing – review & editing; JPA: Scientific guidance, data interpretation, writing – review & editing; SMO: Scientific guidance, data interpretation, writing – review & editing; MMJ: Conceptualization, methodology, apparatus and experimental design, investigation, data analysis oversight, funding acquisition, resources, project administration, supervision, writing – original draft, review & editing.

## Acknowledgements

This research was funded by the National Science Centre, Poland (NCN), under the POLONEZ BIS 3 programme, grant no. 2022/47/P/NZ4/03358. The POLONEZ BIS programme has received funding from the European Union’s Horizon 2020 research and innovation programme under the Marie Skłodowska-Curie grant agreement No. 945339. This research was also funded by the IDUB Platinum programme of Gdańsk University of Technology, grant no. 1/1/2024/IDUB/I.1B/Pt.

The authors thank Prof. Andrzej Czyżewski for welcoming and supporting our research group at the Department of Multimedia Systems, Gdańsk University of Technology, and Prof. Jan Kaczor for his enthusiastic support at the Department of Animal and Human Physiology, University of Gdańsk. We are grateful to Dr. Michał Kucewicz and his research group for stimulating scientific discussions, and to Prof. Israel Nelken, Mousa Karayanni, and the Nelken lab members for their valuable ideas and discussions. We also thank Dr. Dorota Myślińska for her assistance with project ethics and the animal facility staff for their support. Finally, we thank Ms. Olga Szmit for her excellent administrative assistance.

The authors acknowledge the use of ChatGPT (GPT-6, OpenAI) for English language editing, including improvements to grammar, spelling, and clarity. All scientific work, including study design, experiments, scientific content, data analysis, and verification, was conducted independently by the authors, who take full responsibility for the manuscript.

## Data availability

The datasets underlying all figures presented in this study, together with the corresponding analysis and plotting code, are publicly available in the project repository on Figshare (https://doi.org/10.6084/m9.figshare.c.8785329). The source code and analysis scripts are also available on GitHub (https://github.com/DeepBrainLab-PG/switchboard-test).

## Supplementary information

**Table S1.**
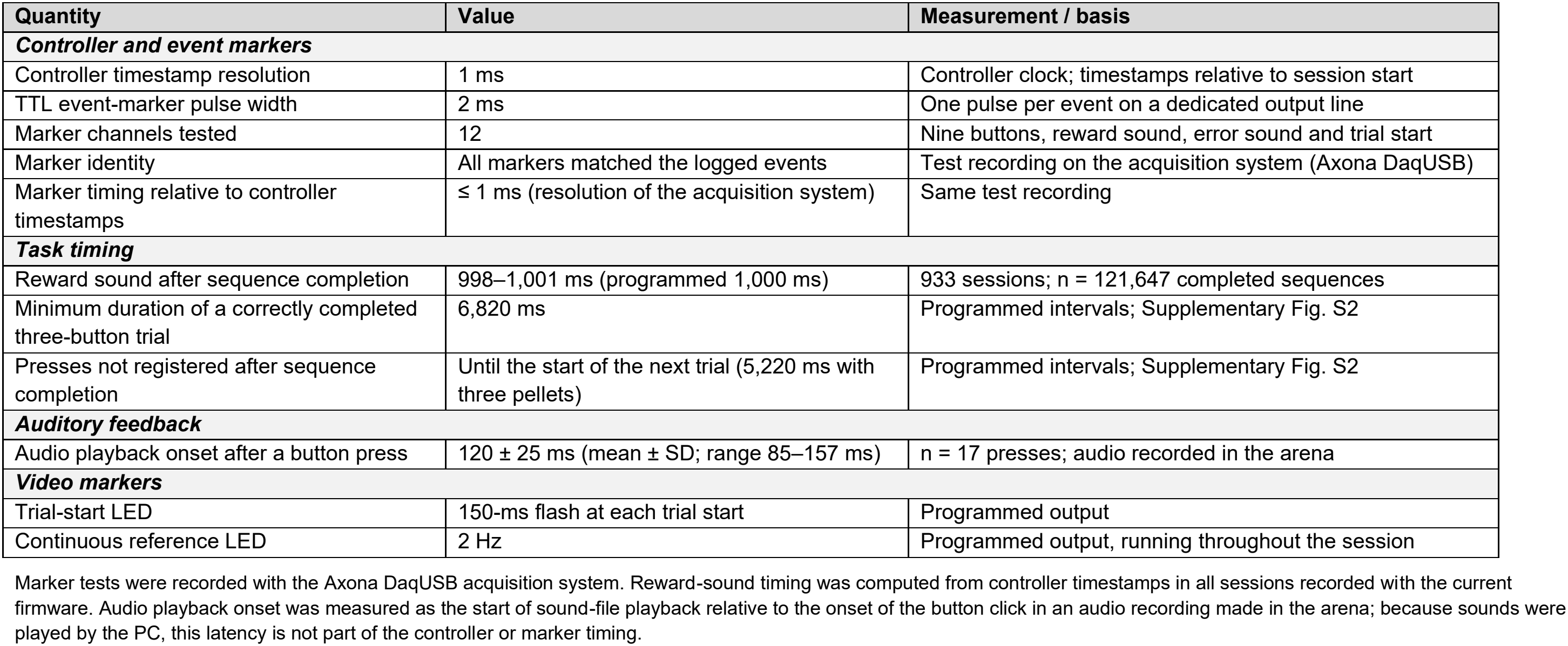
Timing verification of the Switchboard Test.

**Figure S1.**
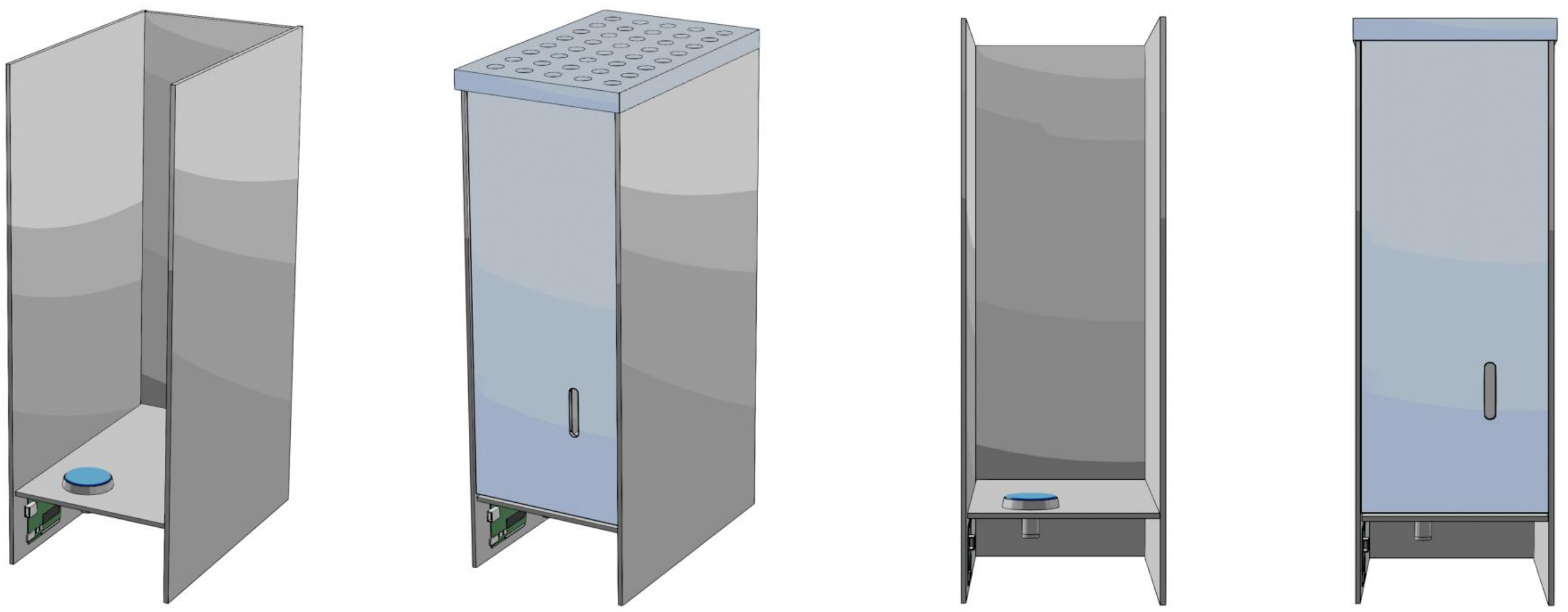
Design of the button-press shaping box. Three-dimensional renderings of the dedicated shaping box used for initial operant conditioning before training in the main apparatus. The box was constructed from 3-mm acrylic panels and equipped with a single illuminated arcade push button controlled by an Arduino UNO microcontroller. The transparent sliding front wall and removable ventilated top cover are shown in open (left) and closed (right) configurations, with perspective (top) and frontal (bottom) views. The box measured 260 × 470 × 160 mm (W × L × H).

**Figure S2.**
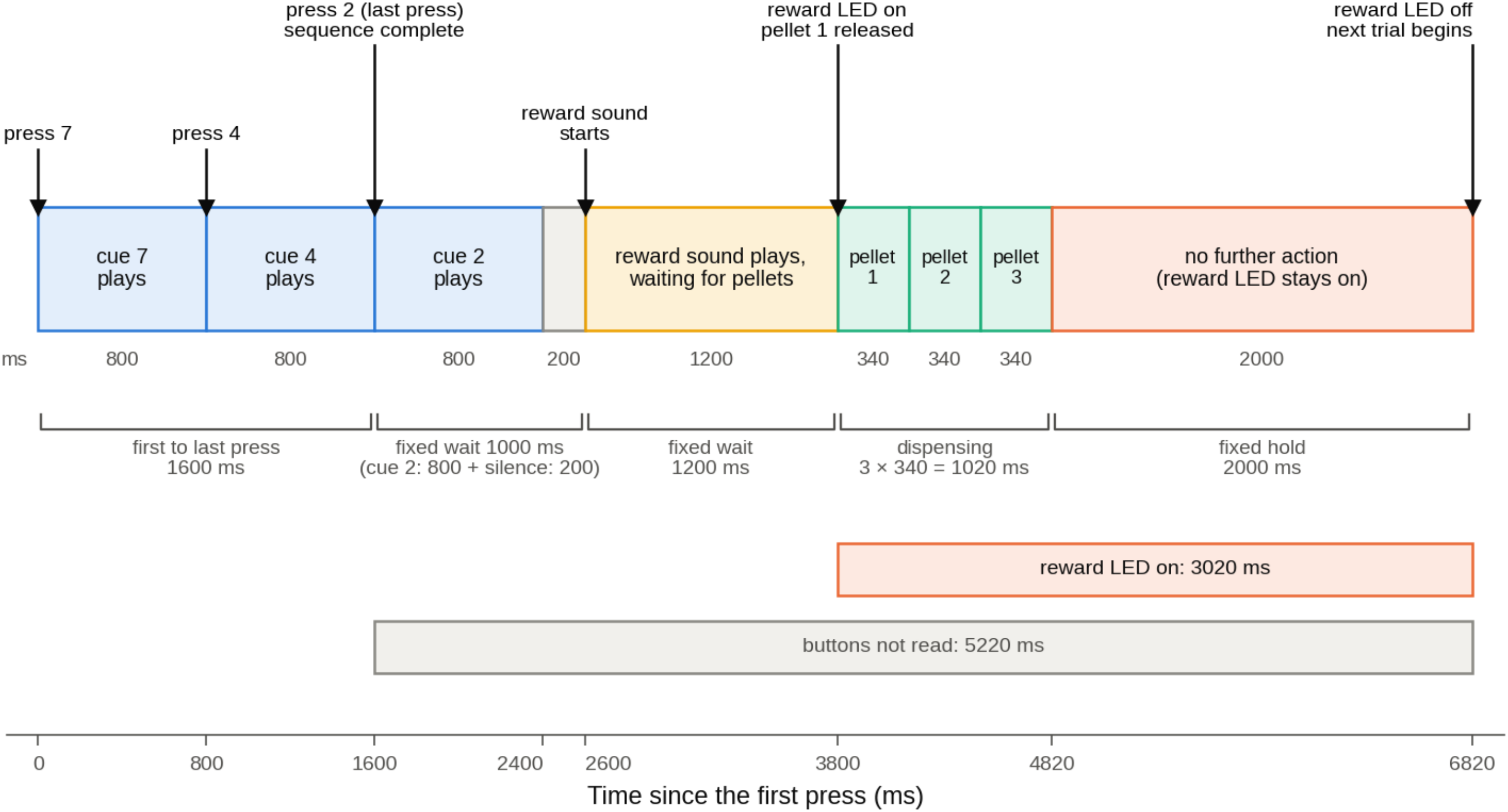
Temporal organization of sequence execution and reward delivery. Schematic timeline illustrating the controller logic for a correctly completed 7→4→2 sequence, with three food pellets delivered as a reward. Each correct button press triggers the corresponding auditory cue (800 ms). Following the final press, a fixed 1,000-ms delay precedes the reward sound, followed by a 1,200-ms delay before pellet dispensing begins. Three pellets are dispensed at 340-ms intervals. The reward LED array is illuminated from the first pellet command until 2,000 ms after the final pellet command. Button presses are not registered during the 5,220-ms interval between sequence completion and the start of the next trial. All timings are shown relative to the first button press.

**Figure S3.**
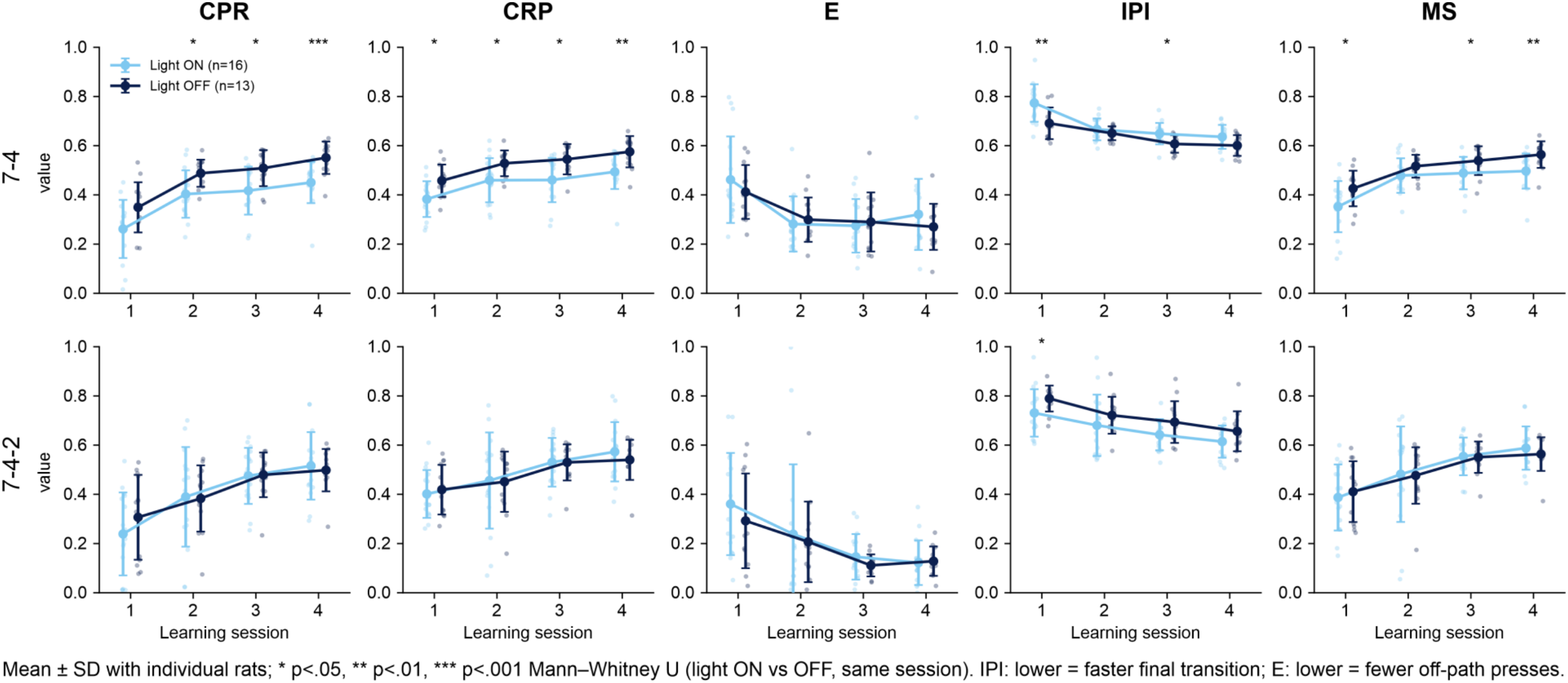
Effects of button illumination on early sequence acquisition. Comparison of behavioral performance during the first four learning sessions with button LEDs enabled (Light ON, n = 16) or disabled (Light OFF, n = 13) for the 7→4 and 7→4→2 training configurations (top and bottom rows, respectively). Five behavioral measures are presented: Correct Press Ratio (CPR), Correct-Response Probability (CRP), off-path error ratio (E), Inter-Press Interval (IPI), and Memory Score (MS). Data are shown as mean ± SD, with individual rats represented by points. Asterisks indicate significant differences between illumination conditions within the same learning session (Mann–Whitney U test; p < 0.05, p < 0.01, p < 0.001).

**Figure S4.**
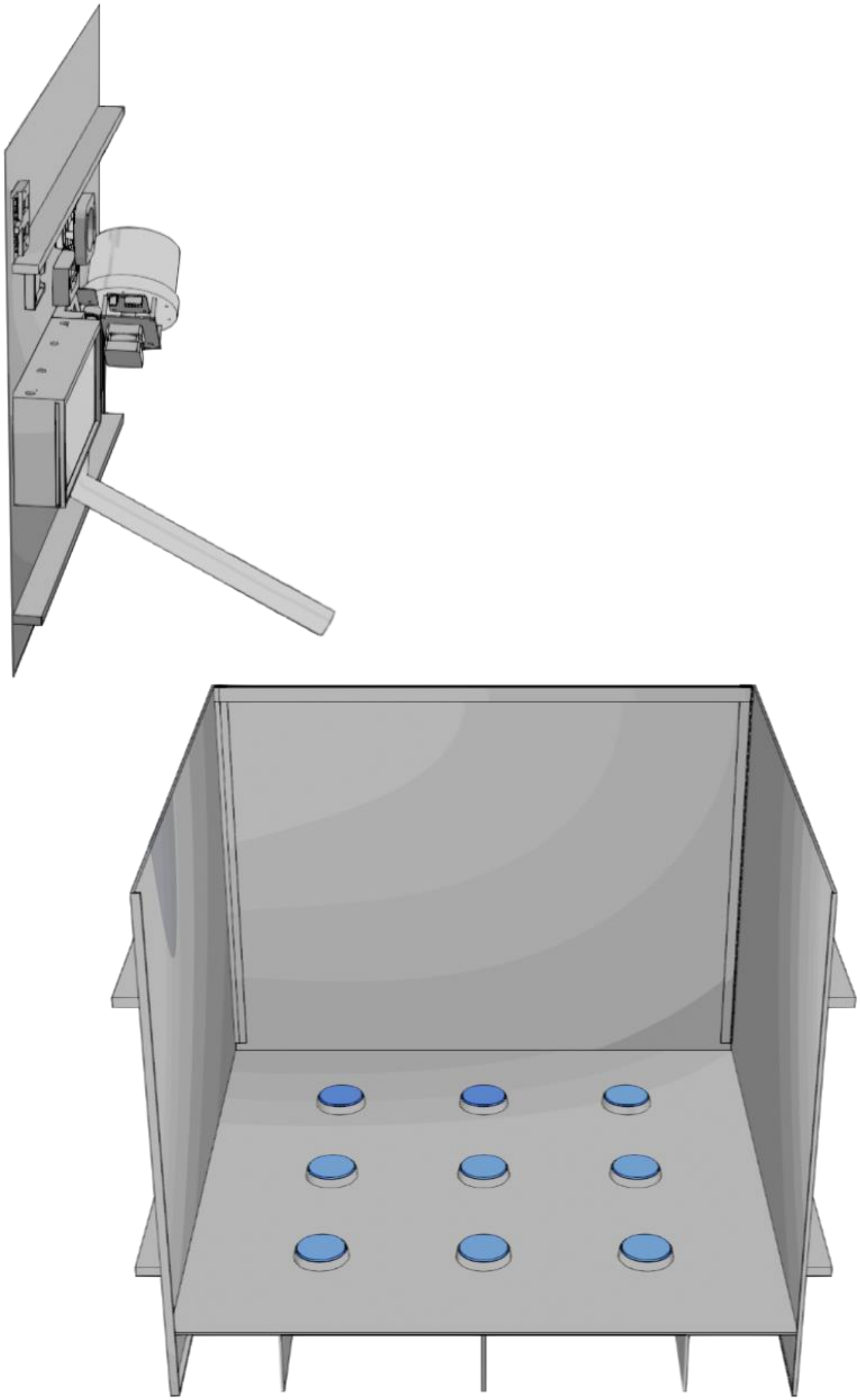
Modified apparatus configuration for spatially variable reward delivery. Three-dimensional rendering of the switchboard apparatus with the interactive wall repositioned outside and above the arena. Food pellets were delivered through an inclined guide toward the center of the arena, where they dispersed to variable locations. The loudspeaker was repositioned accordingly, and the visual reward cue was removed. This configuration allowed sequence performance to be assessed without a fixed reward location.

**Figure S5.**
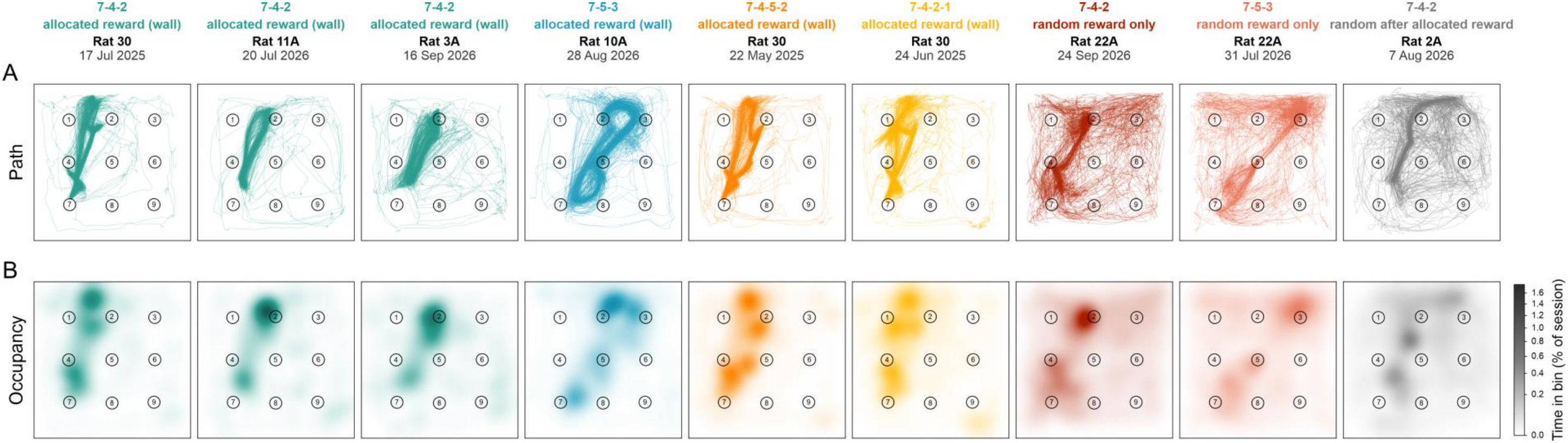
Representative spatial trajectories and occupancy maps across sequence configurations and reward conditions. (A) Movement trajectories and (B) corresponding spatial occupancy heatmaps from representative high-performing sessions under nine experimental configurations. These include the standard 7→4→2 sequence with a fixed reward location (three representative rats), the diagonal 7→5→3 sequence, two extended sequences (7→4→5→2 and 7→4→2→1), the 7→4→2 and 7→5→3 sequences with variable reward locations from the beginning of training, and the 7→4→2 sequence with variable reward locations introduced after training with a fixed reward location. Button positions (1–9) are indicated in each panel. Trajectories are color-coded by experimental configuration, and occupancy heatmaps represent the spatial distribution of time spent in the arena. Rat identifiers and recording dates are provided above each column.

**Video 1. Retrieval of the learned 7→4→2 sequence in the switchboard apparatus.** Representative video showing rat 30 performing sequence retrieval (7→4→2) in the standard apparatus configuration with a fixed reward location. Successful completion of the sequence triggers auditory feedback and delivery of three food pellets, accompanied by illumination of the reward LED array.

