## Supplementary information for "A quantitative operant paradigm for assessing sequential spatial memory in rats"

**Table S1.** Timing verification of the Switchboard Test.

| Quantity | Value | Measurement / basis |
| --- | --- | --- |
| ***Controller and event markers*** | | |
| Controller timestamp resolution | 1 ms | Controller clock; timestamps relative to session start |
| TTL event-marker pulse width | 2 ms | One pulse per event on a dedicated output line |
| Marker channels tested | 12 | Nine buttons, reward sound, error sound and trial start |
| Marker identity | All markers matched the logged events | Test recording on the acquisition system (Axona DaqUSB) |
| Marker timing relative to controller timestamps | ≤ 1 ms (resolution of the acquisition system) | Same test recording |
| ***Task timing*** | | |
| Reward sound after sequence completion | 998–1,001 ms (programmed 1,000 ms) | 933 sessions; n = 121,647 completed sequences |
| Minimum duration of a correctly completed three-button trial | 6,820 ms | Programmed intervals; Supplementary Fig. S2 |
| Presses not registered after sequence completion | Until the start of the next trial (5,220 ms with three pellets) | Programmed intervals; Supplementary Fig. S2 |
| ***Auditory feedback*** | | |
| Audio playback onset after a button press | 120 ± 25 ms (mean ± SD; range 85–157 ms) | n = 17 presses; audio recorded in the arena |
| ***Video markers*** | | |
| Trial-start LED | 150-ms flash at each trial start | Programmed output |
| Continuous reference LED | 2 Hz | Programmed output, running throughout the session |

Marker tests were recorded with the Axona DaqUSB acquisition system. Reward-sound timing was computed from controller timestamps in all sessions recorded with the current firmware. Audio playback onset was measured as the start of sound-file playback relative to the onset of the button click in an audio recording made in the arena; because sounds were played by the PC, this latency is not part of the controller or marker timing.

**Figure S1.**

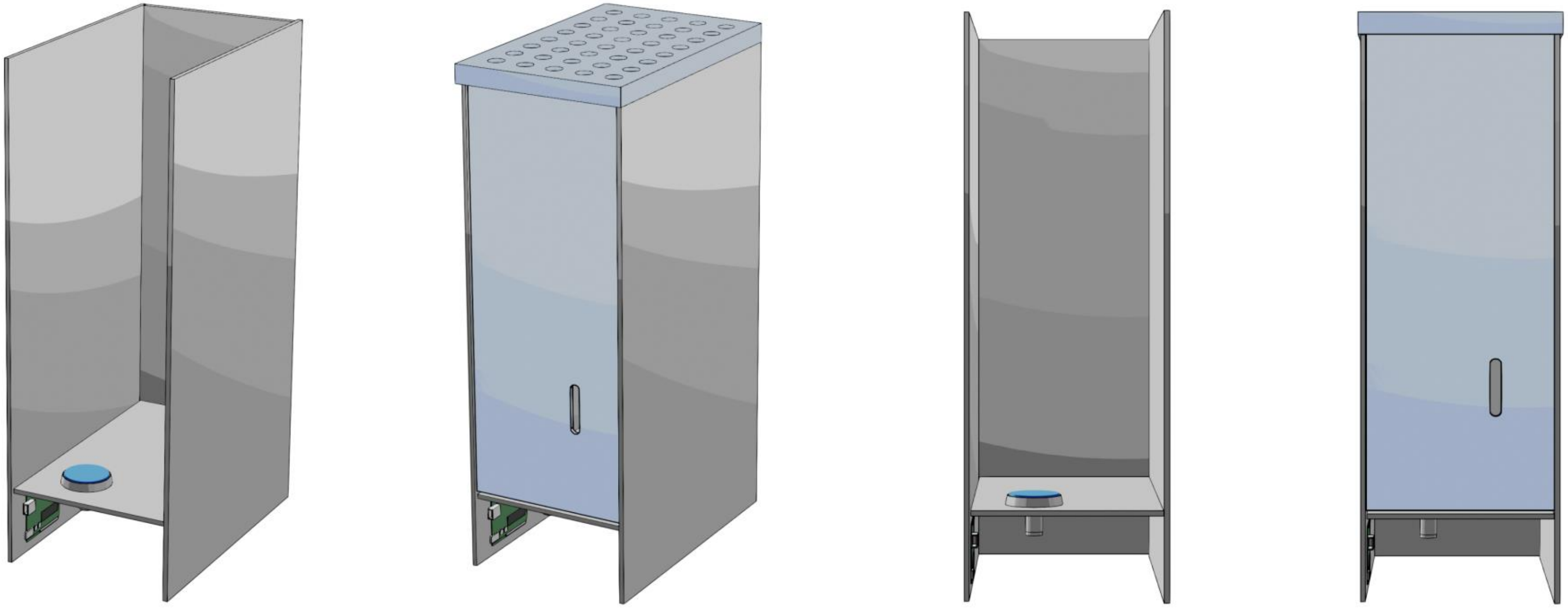

**Figure S1. Design of the button-press shaping box.** Three-dimensional renderings of the dedicated shaping box used for initial operant conditioning before training in the main apparatus. The box was constructed from 3-mm acrylic panels and equipped with a single illuminated arcade push button controlled by an Arduino UNO microcontroller. The transparent sliding front wall and removable ventilated top cover are shown in open (left) and closed (right) configurations, with perspective (top) and frontal (bottom) views. The box measured 260 × 470 × 160 mm (W × L × H).

**Figure S2.**

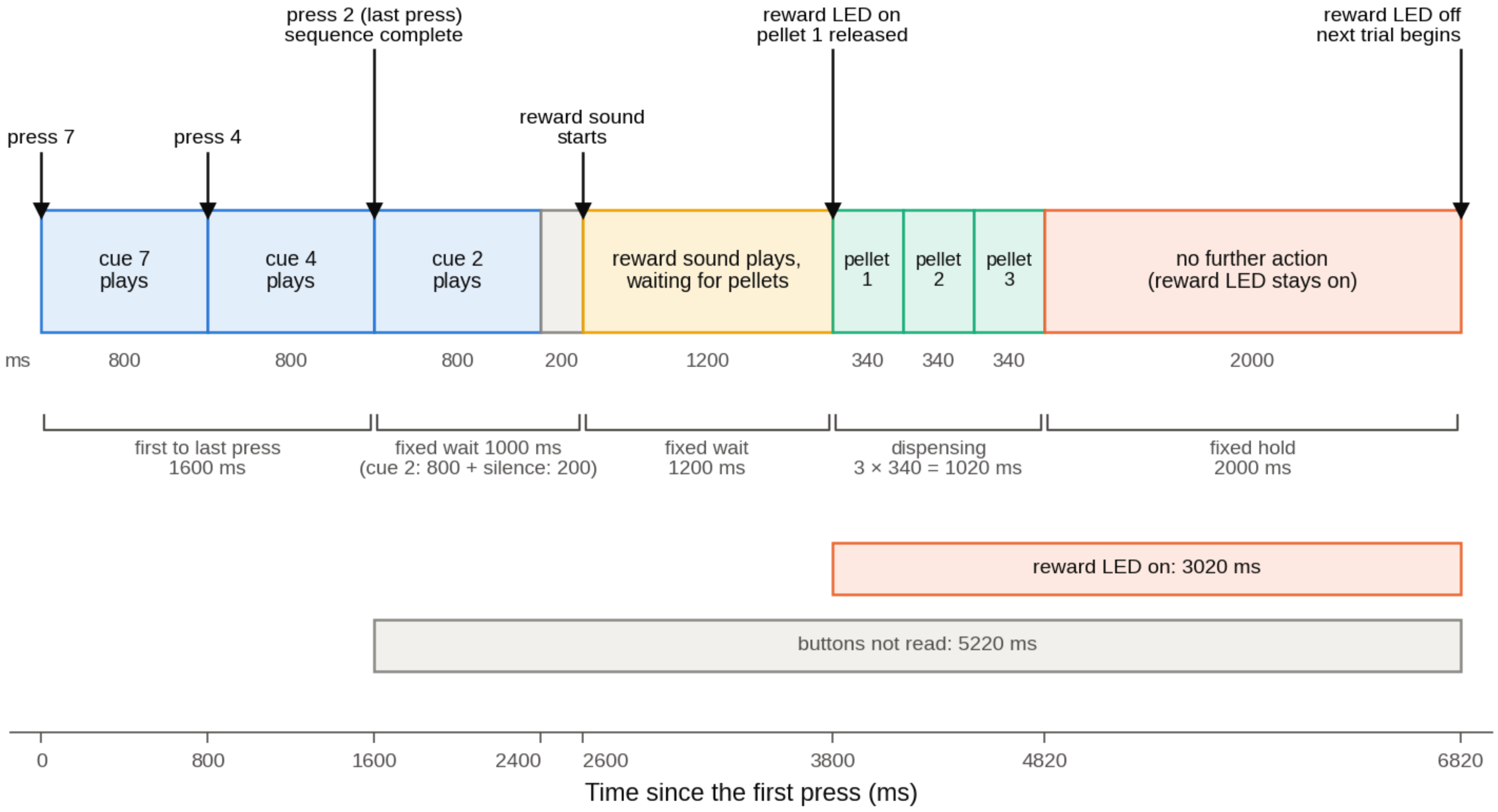


**Figure S2. Temporal organization of sequence execution and reward delivery.** Schematic timeline illustrating the controller logic for a correctly completed 7→4→2 sequence, with three food pellets delivered as a reward. Each correct button press triggers the corresponding auditory cue (800 ms). Following the final press, a fixed 1,000-ms delay precedes the reward sound, followed by a 1,200-ms delay before pellet dispensing begins. Three pellets are dispensed at 340-ms intervals. The reward LED array is illuminated from the first pellet command until 2,000 ms after the final pellet command. Button presses are not registered during the 5,220-ms interval between sequence completion and the start of the next trial. All timings are shown relative to the first button press.

**Figure S3.**

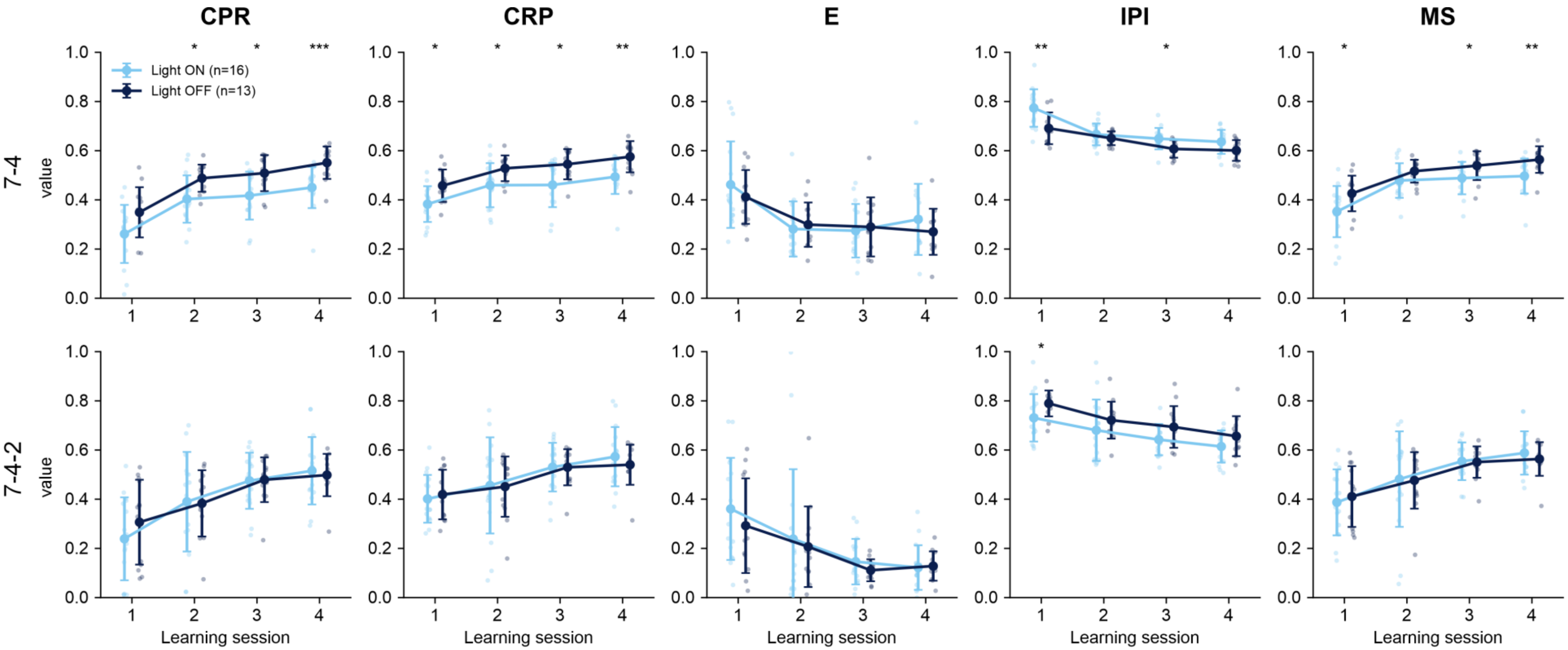


Mean ± SD with individual rats; * p<.05, ** p<.01, *** p<.001 Mann–Whitney U (light ON vs OFF, same session). IPI: lower = faster final transition; E: lower = fewer off-path presses.

**Figure S3. Effects of button illumination on early sequence acquisition.** Comparison of behavioral performance during the first four learning sessions with button LEDs enabled (Light ON, $n = 16$) or disabled (Light OFF, $n = 13$) for the 7→4 and 7→4→2 training configurations (top and bottom rows, respectively). Five behavioral measures are presented: Correct Press Ratio (CPR), Correct-Response Probability (CRP), off-path error ratio (E), Inter-Press Interval (IPI), and Memory Score (MS). Data are shown as mean ± SD, with individual rats represented by points. Asterisks indicate significant differences between illumination conditions within the same learning session (Mann–Whitney U test; $p < 0.05$, $p < 0.01$, $p < 0.001$).

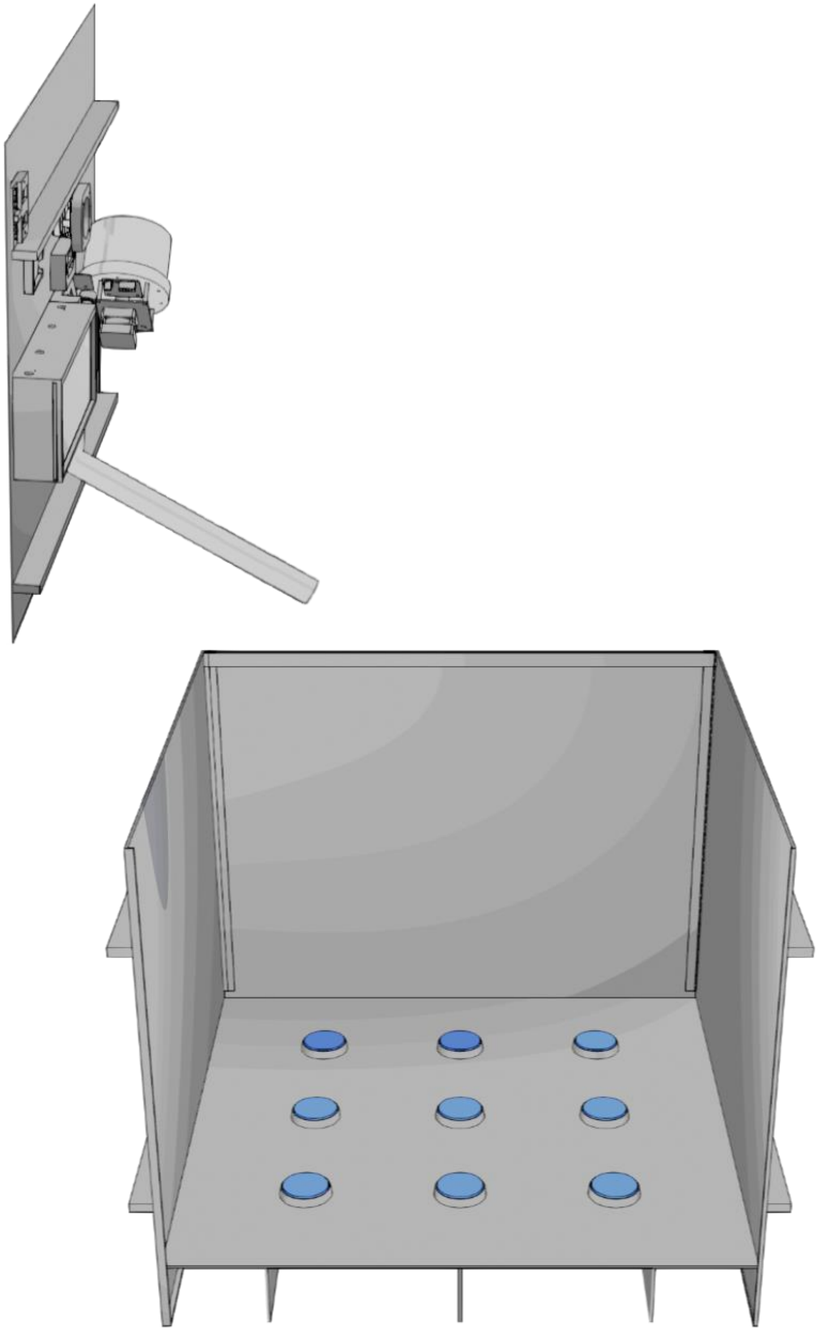

**Figure S4. Modified apparatus configuration for spatially variable reward delivery.** Three-dimensional rendering of the switchboard apparatus with the interactive wall repositioned outside and above the arena. Food pellets were delivered through an inclined guide toward the center of the arena, where they dispersed to variable locations.
The loudspeaker was repositioned accordingly, and the visual reward cue was removed. This configuration allowed sequence performance to be assessed without a fixed reward location.

### Figure S5.

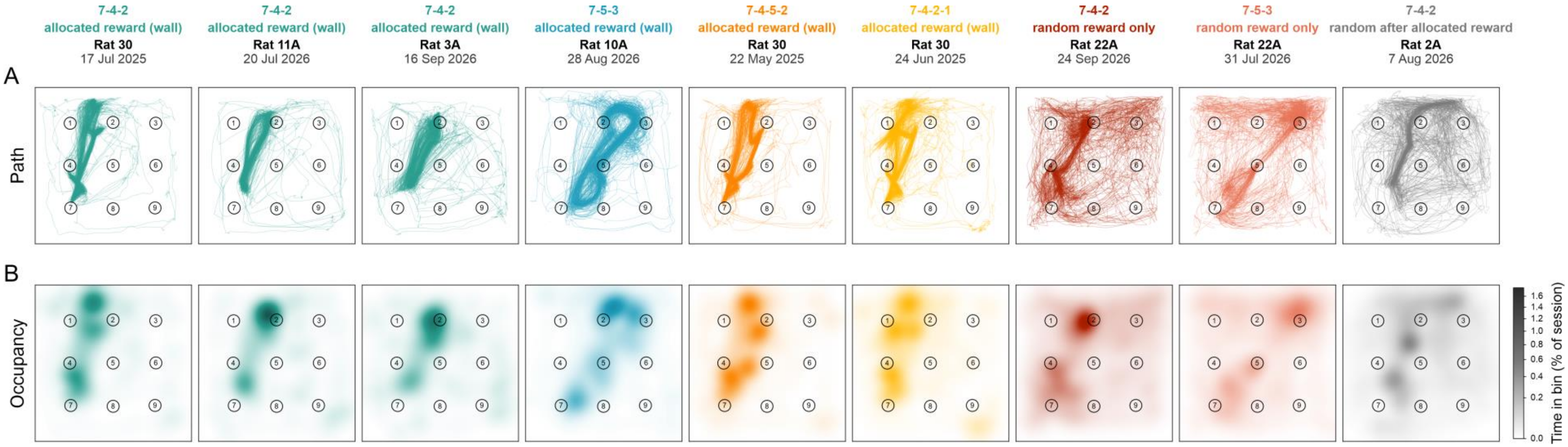


**Figure S5. Representative spatial trajectories and occupancy maps across sequence configurations and reward conditions.**
(A) Movement trajectories and (B) corresponding spatial occupancy heatmaps from representative high-performing sessions under nine experimental configurations. These include the standard 7→4→2 sequence with a fixed reward location (three representative rats), the diagonal 7→5→3 sequence, two extended sequences (7→4→5→2 and 7→4→2→1), the 7→4→2 and 7→5→3 sequences with variable reward locations from the beginning of training, and the 7→4→2 sequence with variable reward locations introduced after training with a fixed reward location. Button positions (1–9) are indicated in each panel. Trajectories are color-coded by experimental configuration, and occupancy heatmaps represent the spatial distribution of time spent in the arena. Rat identifiers and recording dates are provided above each column.
